# Multi-Platform Vaccine Comparison Establishes CPS-CRM197 as a Benchmark Protective Antigen for Inhalational Melioidosis

**DOI:** 10.64898/2026.11.30.770262

**Authors:** Ninaad Lasrado, Sergei S. Biryukov, Michael L. Davies, Christopher P. Klimko, Annika Rössler, Carlos I. Rodriguez, Nathaniel O. Rill, Jennifer L. Dankmeyer, Wendy M. Webster-Zahnow, Taloria K. Wheeler, Jessica Wu, Isabella McConnell, Francisco Armando Granados-Contreras, Andre M. Swamotz, Melissa Hunter, Christopher T. Braun, Deven W. Patrick, Tyrique D. David, Brian A. Smith, Yunuen Hernandez-Viezcas, Elsie I. Martinez, Christian J. Xander, Ronald G. Toothman, Kevin D. Mlynek, Joel A. Bozue, Federico Urbano-Munoz, Sarah B. Weiby, Sineenart Sengyee, Zachary R. Stromberg, Wei He, Dominique Hall, Caleb Trecazzi, Sandra K. G. Peters, Amy Rasley, Nicholas O. Fischer, James B. McLachlan, Lisa A. Morici, Steven A. Kwilas, Lucia M. Principe, Jay W. Hooper, Jessica Z. Kubicek-Sutherland, Mary N. Burtnick, Paul J. Brett, Christopher K. Cote, Dan H. Barouch

**Author notes:** corresponding authors: Correspondence Requests for CPS, CPS-CRM197, and Hcp1-TL should be directed to P.J.B; All other correspondence and requests for materials should be addressed to C.K.C., and D.H.B. ( and). Oak Ridge Institute for Science and Education (Christian J. Xander). contributed equally (Ninaad Lasrado, Sergei S. Biryukov). Contractor – this does not constitute an endorsement by the US Government of this or any other contractor.

## Abstract

*Burkholderia pseudomallei*, a gram-negative bacterium that causes melioidosis, remains a major public health and biodefense concern, and no licensed vaccine is currently available. Previous studies have identified a capsular polysaccharide CPS-CRM197 glycoconjugate and hemolysin co-regulated protein 1 (Hcp1) as among the most advanced protective antigens for melioidosis vaccine development, yet the relative contribution of Hcp1 to protection across vaccine platforms remains incompletely defined. Here, we compared Hcp1 delivered as a recombinant protein, or by DNA, mRNA, self-amplifying RNA (saRNA), as an outer membrane vesicle-associated antigen, or using rhesus adenovirus (RhAd)52 vector, either alone or in combination with CPS-CRM197, in a mouse aerosol challenge model using *B. pseudomallei* K96243. CPS-CRM197-containing regimens induced robust CPS-specific serum IgG responses and were associated with improved survival and reduced acute bacterial burden compared with Hcp1-only regimens. Hcp1 immunogenicity was platform-dependent, with measurable Hcp1-specific humoral and cellular responses in selected protein-, saRNA-, and RhAd52-based regimens. However, Hcp1-only vaccination did not provide protection against mortality, and addition of Hcp1 did not improve CPS-CRM197-mediated protection in the regimens tested. Correlates of protection analyses showed that CPS-specific IgG consistently correlated with reduced bacterial burden whereas Hcp1-specific IgG or T cell responses did not. These data support CPS-CRM197 as the dominant protective antigen in this platform-comparison study and suggest that next-generation melioidosis vaccines should be benchmarked against CPS-CRM197 alone to identify adjunct antigens and formulations that provide reproducible added protection.

## Introduction

Melioidosis is a severe infectious disease caused by the environmental gram-negative bacterium *Burkholderia pseudomallei*, which is found in soil and surface water and causes human infection through percutaneous inoculation, ingestion, aspiration, or inhalation^1,2^. Clinical disease is highly variable, ranging from localized abscesses and chronic infection to acute pneumonia, bacteremia, septic shock, and relapse after apparent clinical resolution^1–3^, which complicates accurate diagnosis and surveillance. The burden of melioidosis also remains underrecognized, and the geographic footprint of *B. pseudomallei* is broader than the classical Southeast Asia-northern Australia axis^1,2,4^. Modeled estimates suggest approximately 165,000 cases and 89,000 deaths annually worldwide, with the true burden likely underestimated because many regions lack routine diagnostic and reporting capacity^5^. Severe weather events, environmental disturbance, climate-associated changes in exposure risk, and recent evidence of local acquisition and environmental detection in the southern United States further support the view that *B. pseudomallei* is an expanding environmental and One Health threat rather than a pathogen restricted to historically recognized endemic regions^1,2,4,6,7^.

The case for vaccination against melioidosis is strengthened by the difficulty of treatment and by the organism’s biodefense relevance. *B. pseudomallei* is intrinsically resistant to multiple antibiotic classes, and clinical management typically requires an intensive intravenous phase followed by months of oral eradication therapy^8,9^, yet relapse or persistent infection can occur^1,2,4^. The bacterium is also highly infectious by the respiratory route and is classified as a Tier 1 select agent^1–3^, underscoring the dual need for vaccines to protect at-risk populations and to serve as medical countermeasures against aerosol exposure. Despite extensive work with live attenuated strains, killed whole-cell preparations, outer membrane vesicles, glycoconjugates, recombinant proteins, DNA vaccines, viral vectors, and other platforms, no licensed human vaccine is available^10–17^.

Among defined subunit vaccine antigens, the capsular polysaccharide (CPS) is one of the strongest preclinical protective immunogens^11,12,18–20^. The predominant CPS expressed by *B. pseudomallei* is an unbranched 6-deoxy-heptan polymer that is broadly expressed by virulent isolates of *B. pseudomallei* and *Burkholderia mallei*, the related bacterium that causes glanders^20,21^. CPS is a virulence determinant that contributes to resistance to phagocytosis by reducing deposition of complement protein C3b, and CPS-specific monoclonal antibodies can passively protect mice against lethal challenge with *B. pseudomallei* and *B. mallei*^22–25^. These features make CPS a biologically grounded vaccine target, particularly for early control of extracellular bacteria and systemic dissemination. Because unconjugated polysaccharides generally induce limited T cell responses, CPS has been advanced as a glycoconjugate vaccine antigen. Conjugation of CPS to carrier proteins like CRM197 (forming CPS-CRM197) has resulted in high-titer CPS-specific antibody responses and provides a defined-subunit strategy for melioidosis and glanders vaccine development^11–14^.

Hemolysin co-regulated protein 1 (Hcp1) has also been prioritized as a vaccine antigen, but for different reasons. Hcp1 is a type VI secretion system-associated protein linked to intracellular pathogenesis and cell-to-cell spread^26,27^. It is conserved, immunogenic, and strongly recognized during natural human infection by interferon (IFN)-γ-secreting T cell responses in patients with melioidosis, where stronger Hcp1- and TssM-specific cellular responses were associated with survival^26,28–31^. These features make Hcp1 a biologically relevant candidate antigen, particularly as a target for cellular immunity. Preclinically, CPS-CRM197 and Hcp1 have been tested as vaccine candidates, either alone or in combination formulated with Alhydrogel and CpG, in C57BL/6 mice against acute inhalational *B. pseudomallei* K96243 challenge^12^. In that setting, Hcp1-containing formulations induced protein-specific antibody and IFN-γ T cell responses, with CPS-CRM197 alone providing partial protection, while CPS-CRM197 plus Hcp1 provided complete survival and substantial culture-negative organ outcomes among survivors. These data established CPS-CRM197 plus Hcp1 as a promising subunit vaccination approach^12–14^. However, the same literature leaves an important question unresolved. The success of an optimized CPS-CRM197 plus Hcp1 protein/adjuvant regimen does not necessarily mean that Hcp1 will provide reproducible additive benefit across vaccine platforms, dosing schedules, routes, or formulation contexts. Hcp1 may be immunogenic without being sufficient for protection, and its contribution may depend on antigen dose, timing, tissue localization, platform-specific innate activation, co-formulation with CPS-CRM197, and the balance between antibody-mediated control of extracellular bacteria and cellular control of intracellular infection^10,14,20,32^. Cumulative *Burkholderia* vaccine studies reinforce that vaccine composition, order, schedule, and platform architecture can substantially alter immune responses, bacterial clearance, and survival.

Here we performed a comparative vaccine-platform study to evaluate the relative contributions of CPS-CRM197 and Hcp1 under a harmonized two-dose regimen. Hcp1 was delivered as a recombinant protein, or by DNA, DNA with an additional signal sequence for enhanced secretion (DNA sec), messenger RNA (mRNA), self-amplifying RNA (saRNA), as an outer membrane vesicle (OMV)-associated antigen, or by rhesus adenovirus (RhAd)52 vector, either alone or in combination with CPS-CRM197. We measured CPS- and Hcp1-specific serum IgG responses, Hcp1-specific IFN-γ T cell responses, acute bacterial burden in blood and organs, survival, and group-level correlates of protection. This design allowed us to ask whether Hcp1 was immunogenic across platforms, whether Hcp1-only immunity was sufficient for protection, and whether adding Hcp1 consistently improved CPS-CRM197-mediated protection.

## Results

### Comparative vaccine-platform design

This vaccine study was designed to compare three antigen groups: CPS-CRM197 alone, Hcp1 alone, and CPS-CRM197 plus Hcp1. CPS-CRM197 was evaluated as the glycoconjugate benchmark, while Hcp1 was delivered across multiple vaccine platforms, including as a recombinant protein, or by DNA, DNA-sec, mRNA, saRNA, as an OMV-associated formulation, and by an RhAd52 vector. This structure allowed antigen class and delivery platform to be evaluated separately (**Figure 1**).

**Figure 1:**
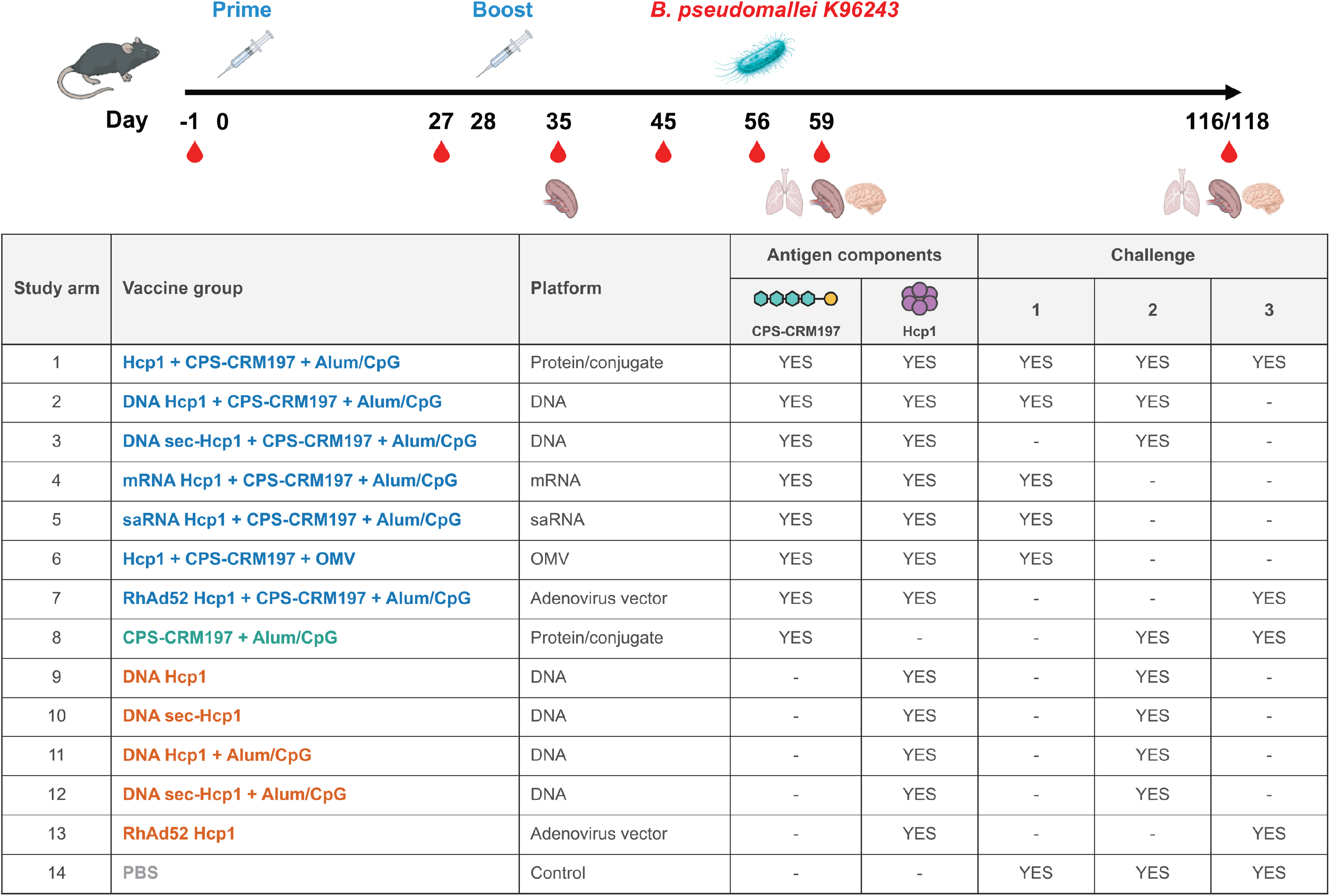
Study design. C57BL/6 mice were primed on Day 0 and boosted on Day 28. Serum was collected at the indicated pre-challenge timepoints for immunogenicity analyses, challenge with *Burkholderia pseudomallei* K96243 was performed on Day 56, acute post-challenge organ burdens were assessed on Day 59, and end-of-study survivor organs were collected on Day 116 or Day 118. The table summarizes the displayed vaccine-group labels, platform, antigen class, and whether CPS-CRM197 and Hcp1 were present in each formulation. Vaccine groups are shown in the manuscript display order used throughout the study.

Mice were primed on Day 0 and boosted on Day 28, followed by a whole-body aerosol challenge with *B. pseudomallei* K96243 on Day 56 (**Figure 1**). Serum was collected at serial pre-challenge timepoints to measure CPS- and Hcp1-specific humoral responses on Days -1, 27, 35, 45, and spleens were collected on Days 35 and 56 followed by *ex vivo* assessment of Hcp1-specific cellular responses by IFN-γ ELISPOT. Acute bacterial burdens were measured on Day 59, three days after aerosol challenges, in blood, spleen, lung, and brain, and surviving animals were followed to the end of the study for terminal organ-burden assessment (**Figure 1**).

### CPS-CRM197 induced a consistent CPS-specific antibody response while Hcp1 immunogenicity was platform-dependent

We first assessed serum antibody responses after priming and boosting. Mice primed with CPS-CRM197 alone or in combination with Hcp1 developed robust CPS-specific IgG responses prior to boosting, by Day 27. On Day 35, seven days following the second vaccine dose, these responses increased even further, with similar trends at Day 45, whereas the Hcp1-only and PBS groups showed no CPS-specific IgG responses (**Figures 2A, S1A, S2A**). CPS-specific IgG responses were not blunted when CPS-CRM197 was administered alone or with Hcp1 delivered as recombinant protein, by DNA, mRNA, saRNA, or as an OMV-associated formulation, or by an RhAd52 vector. By Day 56, immediately before challenge, CPS-specific responses remained clearly detectable in the CPS-CRM197-containing groups, thus showing good kinetics of sustained CPS IgG responses (**Figures 2A, S2A**).

**Figure 2:**
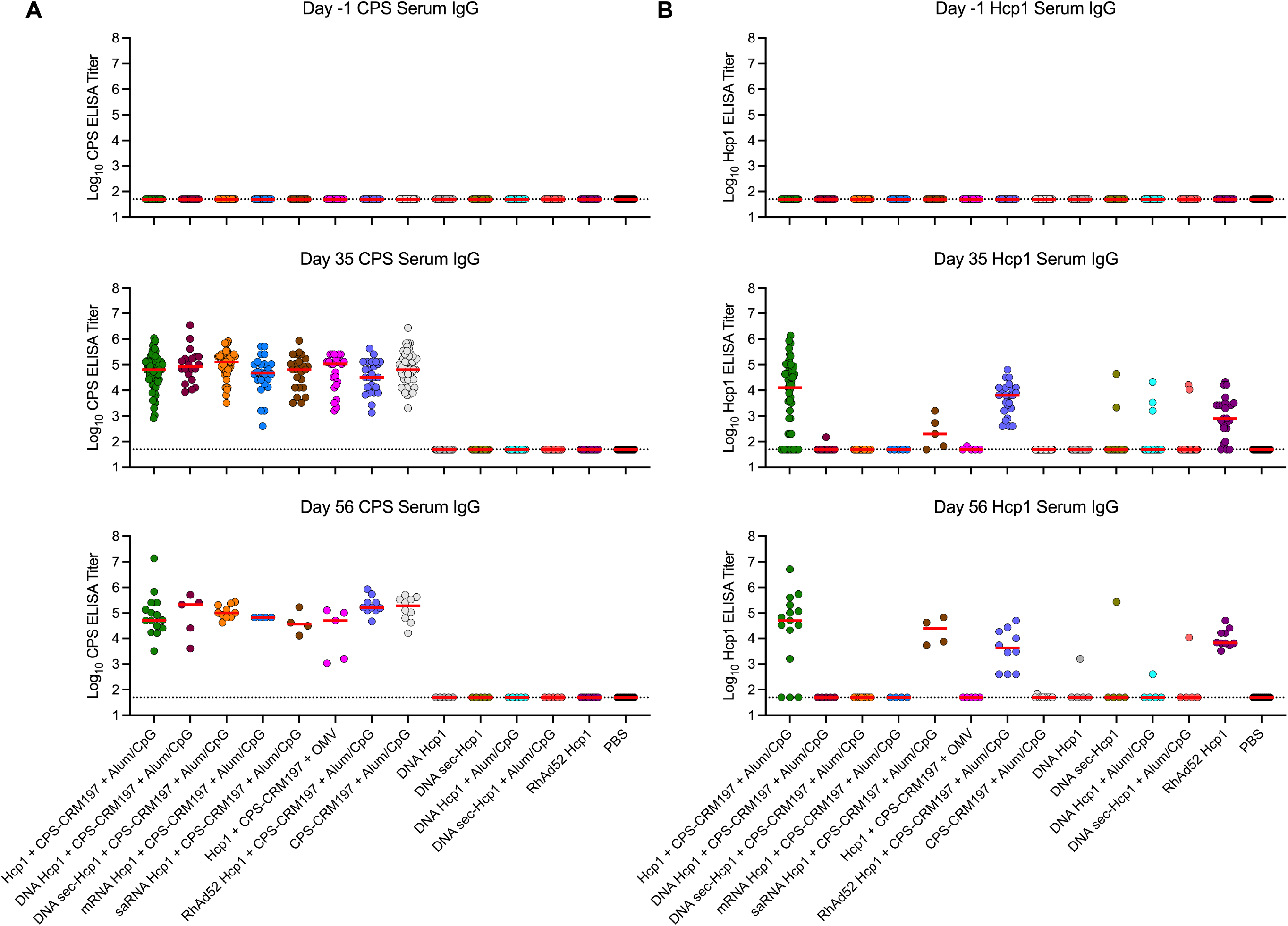
CPS- and Hcp1-specific serum IgG responses in C57BL/6 mice at selected timepoints. Serum ELISA responses measured before challenge. Panel A shows CPS and Panel B shows Hcp1 serum IgG at Day -1, Day 35, and Day 56, respectively. Each point represents an individual mouse, and horizontal red lines indicate group medians. The dotted horizontal line indicates the limit of detection, 50. Titers are shown as log_10_ ELISA titers.

Hcp1-specific antibody responses were much more heterogeneous than CPS responses. On Day 27 post-prime, Hcp1-specific IgG responses were observed only in the recombinant Hcp1 protein formulation and RhAd52 Hcp1-based groups (**Figures S1B, S2B**), whereas no other Hcp1-expressing platform induced detectable Hcp1-specific IgG responses. One-week post-boost on Day 35, Hcp1-specific IgG responses were also detected in saRNA Hcp1 vaccinated mice, in addition to Hcp1 protein and RhAd52 vaccinated mice, and these trends were consistent until Day 56 (**Figures 2B, S1B, S2B**). These data show that CPS-CRM197 reproducibly induced CPS-specific antibody responses, whereas Hcp1-specific humoral immunogenicity depended strongly on the delivery platform and formulation context.

Because Hcp1 has also been associated with cellular immunity in human melioidosis, we evaluated Hcp1-specific IFN-γ ELISPOT responses at available timepoints (**Figure S3**). Hcp1-specific cellular responses were detectable in select groups on Day 35 and Day 56, with the clearest responses in the recombinant Hcp1, saRNA Hcp1, and RhAd52 Hcp1 vaccinated groups (**Figure S3**). These data therefore allowed us to ask whether Hcp1-directed immunity alone, when measurably induced, was sufficient for protection in a subsequent *B. pseudomallei* aerosol challenge.

### CPS-CRM197-containing vaccines restricted acute bacterial burden after aerosol challenge

To evaluate early bacterial control after vaccination, mice were challenged by whole-body aerosol exposure with *B. pseudomallei* K96243 on Day 56 (**Figure 1**). Three days after aerosol challenge, bacterial burdens were measured in the blood, spleen, lung, and brain of select animals from each vaccinated group (**Figure 3**). This acute timepoint provided an organ-level readout of early control and bacterial dissemination. In the blood, CPS-CRM197-containing groups generally had low or undetectable bacterial burden, whereas Hcp1-only groups showed higher or comparable bacteremia relative to the PBS negative control group, except for the RhAd52 Hcp1-only vaccinated mice, which also had low or undetectable levels of blood bacterial burden [*p*<0.01 vs PBS] (**Figure 3A, Table S1**). In the spleen, CPS-CRM197-containing groups again tended to have lower bacterial loads, with the exception of saRNA Hcp1 (**Figure 3B, Table S1**). This phenomenon was strikingly opposite in Hcp1-only vaccinated groups and PBS, where high levels of bacterial burden were seen in the spleen. These systemic compartments suggested that CPS-CRM197-associated immunity more effectively limited early dissemination and bacterial burden than Hcp1-mediated immunity (**Figures 3A, B**).

**Figure 3.**
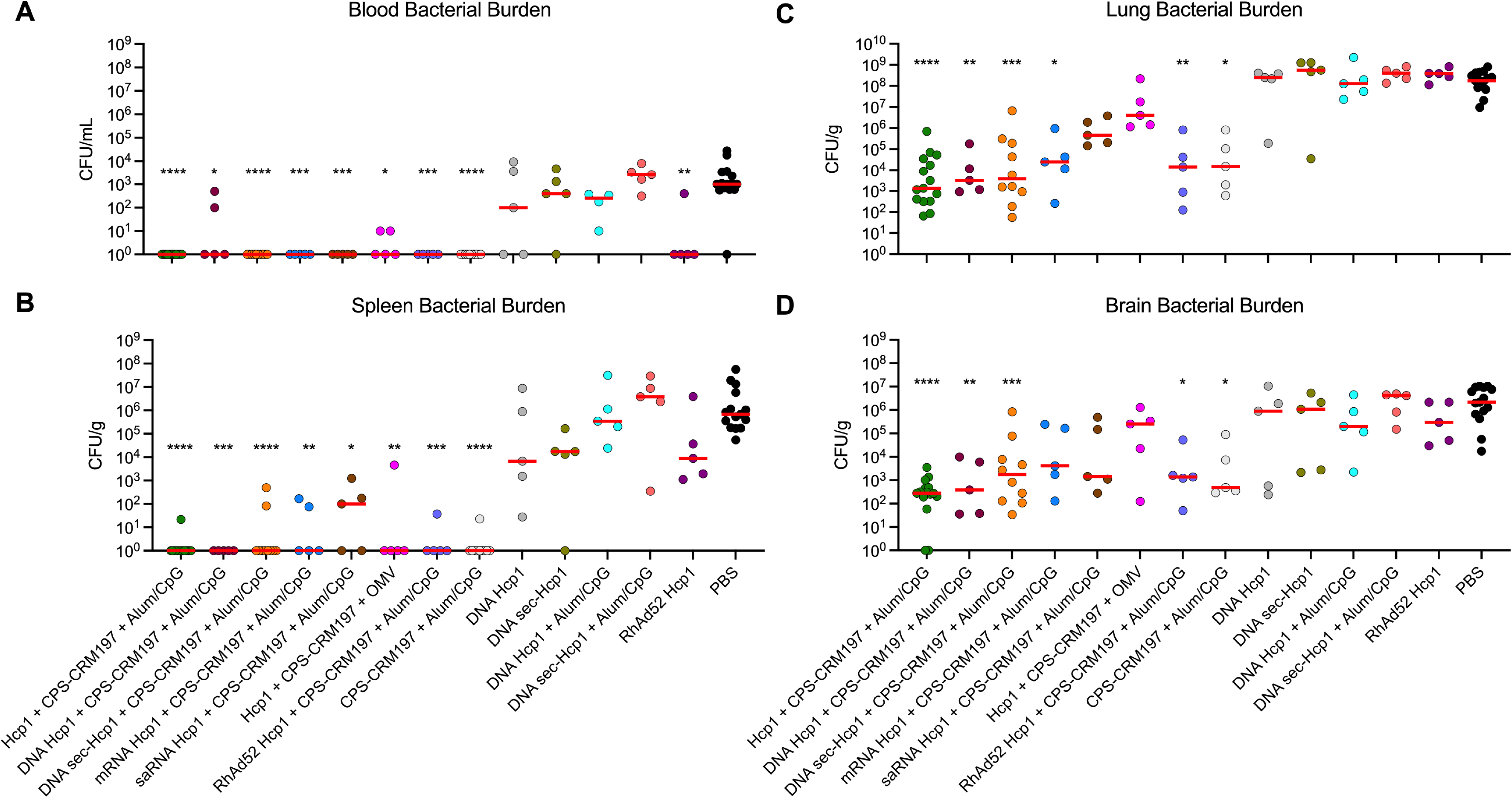
Acute Day 3 post-challenge bacterial burden in blood and organs in C57BL/6 mice after exposure to aerosolized *B. pseudomallei*. Panel A shows blood burden, Panel B spleen burden, Panel C lung burden, and Panel D brain burden. Each point represents an individual mouse. Red horizontal lines indicate group medians. Blood burden is shown as CFU/mL and tissue burdens are shown as CFU/g, with axes displayed on a logarithmic scale. These panels provide the organ-level efficacy readout complementing the survival analyses and show that lower burden is more consistently associated with CPS-CRM197-containing regimens than with Hcp1-directed immunogenicity alone.

The lung, as the primary site of aerosol challenge, showed more variability. CPS-CRM197-containing regimens generally showed improved control relative to Hcp1-only groups and PBS, with the exception of the CPS-CRM197 plus saRNA-Hcp1 and OMV groups which also had higher lung bacterial burdens than other CPS-CRM197-containing groups (**Figure 3C, Table S1**). Bacterial burdens in the brain followed a similar overall pattern, with most of the CPS-CRM197-containing groups showing lower bacterial loads than Hcp1-only and PBS groups, consistent with reduced dissemination (**Figure 3D, Table S1**).

Overall, CPS-CRM197-containing regimens were associated with reduced acute bacterial burden across multiple tissue compartments, whereas Hcp1-only regimens did not achieve the same pattern of systemic control. These findings suggested that CPS-CRM197-associated immunity restricted early bacterial dissemination, but it was important to investigate if these results translate into durable protection from mortality by performing survival analyses.

### Hcp1-only regimens did not protect against mortality

Following aerosol challenge, mice were monitored for 60 days to evaluate survival (**Figure 4**). We performed three challenge studies involving multiple vaccinated cohorts over several years and the individual cohort results are described in **Figure S4**. Across all groups, survival was associated with vaccines containing CPS-CRM197 and not Hcp1 (**Figure 4A**). Focused comparisons further supported the importance of CPS-CRM197-containing regimens. CPS-CRM197 groups, with or without Hcp1, generally showed improved survival compared with PBS and Hcp1-only groups, whereas Hcp1-only regimens provided limited to no protection against mortality under the two-dose schedule tested (**Figure 4B**). CPS-CRM197 plus Alum/CpG alone provided approximately 50% protection, reinforcing its role as the central benchmark for evaluating whether Hcp1 added any benefit beyond the glycoconjugate alone (**Figure 4C**). In no case did the addition of Hcp1 substantially improve CPS-CRM197 mediated protection, and in some groups, particularly when Hcp1 was delivered using the saRNA or OMV platform, its addition appeared to reduce CPS-CRM197-mediated protection.

**Figure 4.**
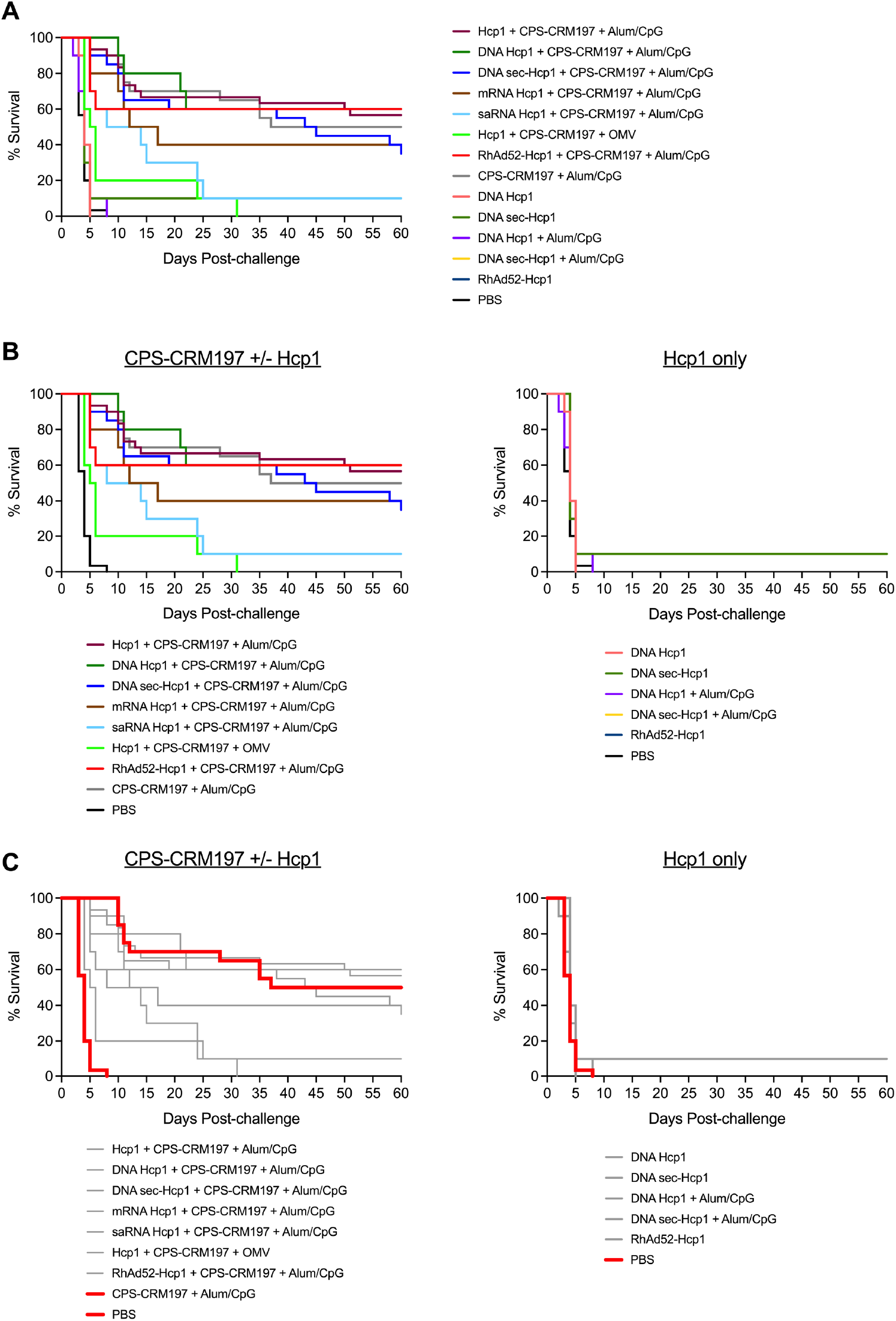
Survival of C57BL/6 mice through 60 days after challenge with aerosolized *B. pseudomallei* across all groups and focused CPS-CRM197 versus Hcp1 comparisons. Kaplan-Meier survival curves after challenge with *B. pseudomallei* K96243. Panel A shows survival across all vaccine groups. Panel B focuses on the CPS-CRM197-containing regimens, with the left panel showing the subset of CPS-containing groups with or without Hcp1 and Hcp1-only groups. Panel C highlights CPS-CRM197 + Alum/CpG and PBS in the CPS-containing groups with or without Hcp1 and Hcp1-only groups. These focused comparisons are intended to assess whether adding Hcp1 to CPS-CRM197 clearly improves protection over CPSCRM197 alone, and whether Hcp1-only regimens are protective in the absence of CPS-CRM197.

The Hcp1-only groups were informative because some platforms induced detectable Hcp1-directed immune responses but still failed to provide protection. Thus, the limited efficacy of Hcp1-only regimens was not explained solely by a lack of Hcp1-specific immune responses. Instead, these data indicate that Hcp1-directed immunity, as induced by the tested platforms and schedule, was not sufficient to reproduce the protection associated with CPS-CRM197-containing regimens (**Figures 4, S5, S6**).

### CPS-specific IgG correlated with protection more consistently than Hcp1-specific responses

We next asked whether pre-challenge immune responses explained the pattern of protection. We evaluated correlates of protection using a focused five-group comparison that included Hcp1+CPS-CRM197+Alum/CpG, RhAd52-Hcp1+CPS-CRM197+Alum/CpG, CPS-CRM197+Alum/CpG, RhAd52-Hcp1, and PBS. We chose RhAd52 for this analysis as it was the only Hcp1-encoding vaccine platform that consistently induced Hcp1-specific immune responses, in addition to the recombinant Hcp1 protein, at all time-points. Higher CPS-specific IgG titers in CPS-CRM197 vaccinated groups highly correlated with lower bacterial burdens in blood (ρ=-0.54, *p*=0.006), spleen (ρ=-0.80, *p*<0.001), lung (ρ=-0.70, *p*<0.001), and brain (ρ=-0.70, *p*<0.001) and survival (ρ=0.89, *p*=0.044) (**Figures 5, S7**). However, we did not observe any correlations between Hcp1-specific IgG or T cell responses and reductions in bacterial burdens or survival (**Figures 5, S7, S8**). This discordance indicates that the magnitudes of Hcp1-binding antibody and IFN-γ T cell responses measured here were not reliable predictors of reductions in bacterial dissemination and protection.

**Figure 5.**
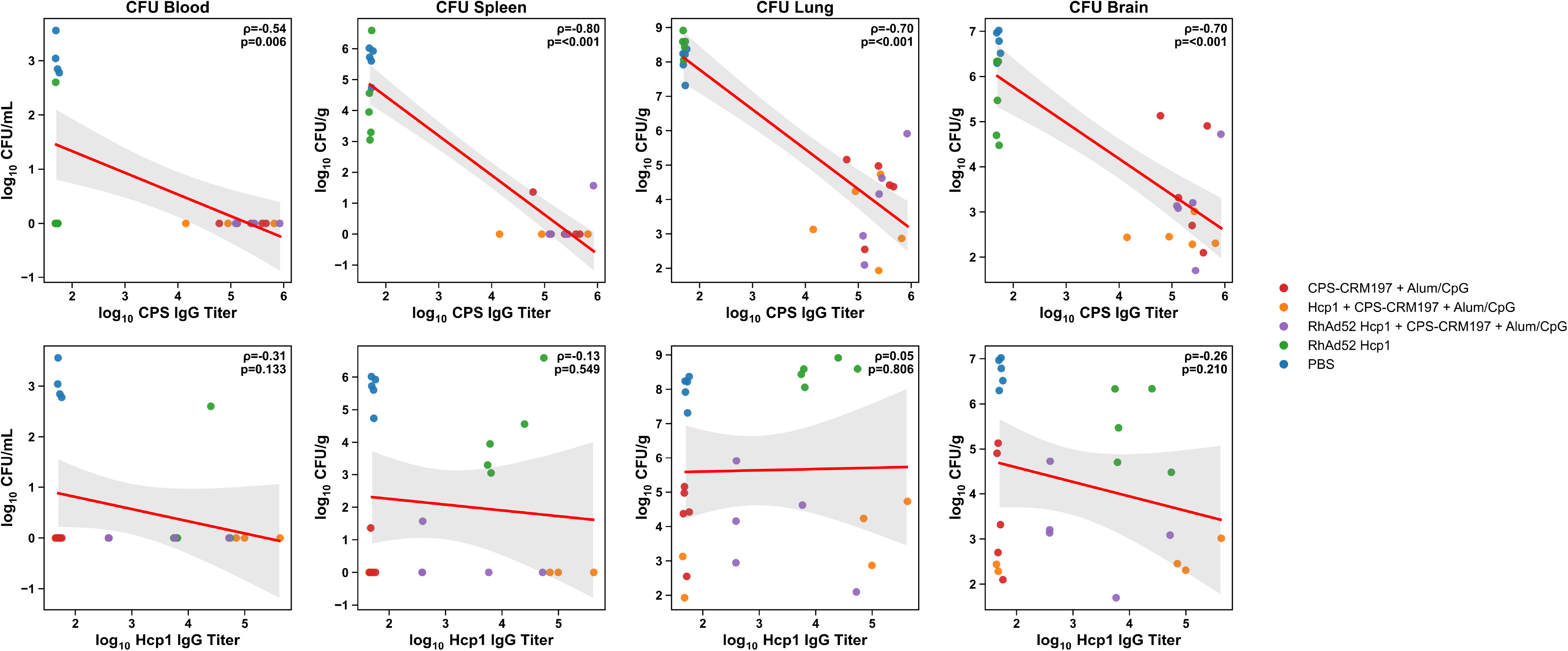
Correlates of protection in C57BL/6 mice. Correlates of protection between pre-challenge serum antibody responses and protection outcomes in the focused five-group comparison set. The top row shows log_10_ CPS IgG titer versus blood, spleen, lung, and brain burden. The bottom row shows log_10_ Hcp1 IgG titer versus the same organ-burden endpoints. Each point represents one vaccine group: CPS-CRM197 + Alum/CpG, Hcp1 + CPS-CRM197 + Alum/CpG, RhAd52 Hcp1 + CPS-CRM197 + Alum/CpG, RhAd52 Hcp1, or PBS. Red lines indicate fitted trend lines with gray confidence shading. Spearman rho and p values are shown in each panel. These plots illustrate that CPS-directed humoral immunity aligns more strongly and consistently with lower bacterial burden than Hcp1-directed humoral immunity across the targeted comparison groups.

A broader group-level correlation matrix involving all vaccinated groups also supported the same observation, where CPS-specific IgG titers correlated highly with protection and reduction in bacterial burden, but Hcp1-specific IgG titers and T cell responses did not correlate with reductions in bacterial dissemination and survival (**Figure S9**). Nevertheless, the consistency across bacterial burden, survival, and antibody analyses supports that CPS-specific humoral immunity was the dominant protective correlate signal measured in this dataset.

We finally evaluated the end-of-study organ bacterial burdens in surviving animals to evaluate whether survival—mostly in the CPS-CRM197 groups—was accompanied by bacterial clearance. Some animals that survived challenge still had detectable bacteria in terminal organ samples, indicating that survival did not uniformly reflect sterilizing immunity (**Figure S10**). Overall, CPS-CRM197-containing regimens provided the most consistent protection against acute dissemination and mortality, whereas Hcp1-specific immunogenicity was platform-dependent and using this two-dose immunization regimen did not reproducibly confer protection against an aerosol challenge.

## Discussion

A central challenge in melioidosis vaccine development is identifying antigen combinations that provide reproducible protection across vaccine platforms, schedules, and challenge models^1,2,20^. CPS-CRM197 and Hcp1 are among the most advanced defined subunit antigens for melioidosis, but the independent contribution of Hcp1 and its additive value beyond CPS-CRM197 have remained incompletely defined. In this study, we compared CPS-CRM197 and Hcp1 across multiple vaccine platforms in a mouse aerosol challenge model using *B. pseudomallei* K96243. CPS-CRM197-containing regimens induced robust CPS-specific serum IgG responses and were associated with reduced acute bacterial burdens and improved survival. In contrast, Hcp1-specific immunogenicity was platform-dependent. Hcp1-specific IgG and IFN-γ responses were detectable in selected recombinant protein-, saRNA-, and RhAd52-based regimens, but Hcp1-only vaccination did not protect against mortality, and the addition of Hcp1 did not improve CPS-CRM197-mediated protection at the doses used in these studies. These data identify CPS-CRM197 as the dominant protective vaccine candidate and do not suggest additive protective value of Hcp1. The CPS-CRM197 findings are consistent with prior studies showing that CPS is a protective surface polysaccharide antigen and that CPS-CRM197 glycoconjugates induce CPS-specific antibody responses and protect against acute melioidosis^11,12,18^. CPS contributes to *B. pseudomallei* virulence and resistance to complement-mediated clearance, and polysaccharide-specific monoclonal antibodies can passively protect mice against lethal challenge^22–25^. In the present study, CPS-specific IgG was induced consistently across CPS-CRM197-containing regimens, including when CPS-CRM197 was combined with multiple Hcp1 delivery platforms. CPS-specific IgG also correlated more consistently with reduced bacterial burdens and survival than Hcp1-specific IgG or Hcp1-directed IFN-γ responses, which supports CPS-specific humoral immunity as the strongest measured protective signal in this study.

The acute bacterial-burden data further supports a dominant role for CPS-CRM197-associated immunity. CPS-CRM197-containing regimens were associated with lower bacterial burdens across blood, spleen, lung, and brain, which together capture bacteremia, systemic dissemination, pulmonary infection, and severe extrapulmonary spread after aerosol challenge. These data suggest that CPS-CRM197-associated immunity restricted early bacterial dissemination rather than only delaying mortality. However, some surviving animals still had detectable bacteria in terminal organ samples, indicating that survival did not uniformly reflect sterilizing immunity. Thus, as determined from this and past studies, acute bacterial control, survival, and complete bacterial clearance should be considered related but distinct efficacy endpoints in future melioidosis vaccine studies.

Hcp1 is associated with the cluster 1 type VI secretion system, a major virulence determinant involved in intracellular pathogenesis and cell-to-cell spread^26,27^. Human studies have shown that IFN-γ-secreting T cell responses to Hcp1 and TssM are associated with survival in melioidosis patients, and Hcp1-specific antibodies can mediate antibody-dependent cellular phagocytosis^29,30^. In the present study, however, Hcp1-directed immunity was induced in selected platform contexts but did not predict protection or add reproducibly to CPS-CRM197-mediated efficacy in mice at the doses tested. This separation between Hcp1 immunogenicity and protection argues against the simple explanation that Hcp1-only regimens failed solely because Hcp1 was not immunogenic. Indeed, the addition of Hcp1 did not improve survival or acute bacterial burden compared with CPS-CRM197 alone. Additional features of Hcp1-directed immunity not captured by serum binding antibody or bulk splenocyte IFN-γ ELISPOT assays may warrant further investigation.

These findings need to be reconciled with prior studies showing protection with CPS-CRM197 plus Hcp1. In a prior study, CPS-CRM197, CPS-CRM197 plus Hcp1, and CPS-CRM197 plus TssM were formulated with Alum/CpG and tested in C57BL/6 mice against an acute inhalational *B. pseudomallei* K96243 challenge^12^. CPS-CRM197 alone provided partial protection, whereas CPS-CRM197 plus Hcp1 provided improved outcomes^12^, although this involved a three-dose vaccination regimen with 10-fold higher antigen concentrations compared to the two-dose low antigen concentration regimen in our current study. More recent studies have continued to support CPS-CRM197/Hcp1-containing subunit vaccines while also showing that vaccine composition, immunostimulant use, and order of vaccine delivery can alter antibody responses, cellular responses, bacterial clearance, and survival^13,14^. The present study asked whether Hcp1 provided incremental protection over CPS-CRM197 when delivered using distinct vaccine platforms under a harmonized two-dose regimen. Under these conditions, the addition of Hcp1 using multiple platforms did not improve CPS-CRM197-mediated protection and, when delivered using the saRNA or OMV platform, appeared to compromise protection.

Several factors may explain why Hcp1 did not enhance CPS-CRM197-mediated protection in this study. Recombinant Hcp1 protein formulated with Alum/CpG is immunologically distinct from Hcp1 expressed by DNA, mRNA, saRNA, RhAd52 vector, or OMV-associated platforms. Hcp1 may also require a threshold magnitude or quality of T cell priming that only selected formulations achieve. In addition, Hcp1 may contribute more strongly to intracellular bacterial control or durable clearance than to early extracellular dissemination, whereas the acute burden readouts in this study may preferentially capture CPS-mediated antibody effects.

Limitations of this study include the use of a single mouse strain, challenge strain, aerosol model, and two-dose immunization schedule. The contribution of Hcp1 may differ with other challenge doses, *B. pseudomallei* strains, host backgrounds, routes of immunization, or schedules. Human studies linking Hcp1-specific responses to survival were conducted in naturally infected patients rather than vaccinated hosts, which further limits direct comparison with the present mouse vaccination model. The vaccine panel was intentionally broad, and platforms differed in antigen format, expression strategy, formulation, and likely antigen dose. This breadth was central to the study design but limits direct mechanistic attribution. Hcp1 expression was inferred from immunogenicity and was not directly quantified for every nucleic-acid or vectored construct. Cellular immunity was assessed primarily by IFN-γ ELISPOT of splenocytes, which does not define the responding cell type, memory phenotype, or functional quality of the response. Future studies should pair CPS-CRM197 benchmarking with functional antibody assays, deeper Hcp1-specific cellular profiling, and direct comparisons of optimized Hcp1 formulations to determine when Hcp1 provides reproducible benefit beyond the glycoconjugate backbone.

Taken together, these data refine the interpretation of CPS-CRM197 and Hcp1 vaccine antigens. CPS-CRM197-associated humoral immunity was a consistent protective signal in this platform-comparison study, whereas Hcp1 immunogenicity was platform-dependent and did not provide added protection at the doses tested. Future melioidosis vaccine studies should utilize CPS-CRM197 as a benchmark protective vaccine candidate and add additional antigens when they provide reproducible incremental benefit.

## Acknowledgements

The authors thank Dr. Traci Pals and Dr. Bob Webb for their guidance and support.

## Author Contributions

N.L., S.S.B., M.L.D., C.P.K., A.R., C.I.R., N.O.R., J.L.D., W.M.W.-Z., T.K.W., J.W., I.M., F.A.G.-C., A.M.S., M.H., C.T.B., D.W.P., T.D.D., B.A.S., Y.H.-V., E.I.M., C.J.X., R.G.T., K.D.M., J.A.B., F.U.-M., S.B.W., S.S., Z.R.S., W.H., D.H., C.T., S.K.G.P., A.R., N.O.F., J.B.M., L.A.M., S.A.K., L.M.P., J.W.H., M.N.B., and P.J.B. designed the vaccines and performed the in vitro and animal experiments. J.Z.K.S., C.K.C., and D.H.B. supervised the studies. N.L., S.S.B., C.K.C., and D.H.B. wrote the paper with input from all co-authors.

## Data and Materials Availability

All data are available in the manuscript or the supplementary material.

## Author disclaimers

The opinions, interpretations, conclusions, and recommendations presented are those of the author and are not necessarily endorsed by the U.S. Army or the Department of Defense. This research was supported in part by an appointment to the Department of Defense (DOD) Research Participation Program administered by the Oak Ridge Institute for Science and Education (ORISE) through an interagency agreement between the U.S. Department of Energy (DOE) and the DOD. ORISE is managed by Oak Ridge Associated Universities (ORAUs) under DOE contract number DE-SC00014664. All opinions expressed in this paper are the author’s and do not necessarily reflect the policies and views of DOD, DOE or ORAU/ORISE. Pacific Northwest National Laboratory is a multi-program national laboratory operated by Battelle Memorial Institute for the U.S. DOE under Contract DE-AC05-76RL01830. Part of this work was performed under the auspices of the U.S. Department of Energy by Lawrence Livermore National Laboratory under Contract DE-AC52-07NA27344. Research was conducted under an Institutional Animal Care and Use Committee (IACUC) approved protocol in compliance with the Animal Welfare Act, Public Health Service Policy on Humane Care and Use of Laboratory Animals, and other federal statutes and regulations relating to animals and experiments involving animals. The facility where this research was conducted is accredited by the AAALAC International and adheres to the principles stated in The Guide for the Care and Use of Laboratory Animals, National Research Council, 2011. The use of either trade or manufacturers’ names in this report does not constitute an official endorsement of any commercial products. This report may not be cited for purposes of advertisement.

## Materials and methods

### Preparation of vaccine candidates and bacteria CPS and HCP1 protein vaccines

CPS, CPS-CRM197 glycoconjugates, and recombinant, tagless Hcp1 (Hcp1-TL) were prepared as previously described^33^. Alhydrogel 2% and CpG (ODN 2006) were obtained from Invivogen. For mouse immunizations, the subunit vaccine formulations contained CPS-CRM197 (0.25 µg CPS/dose as a conjugate), Hcp1-TL (0.5 µg per dose), Alhydrogel (250 µg per dose), and ODN 2006 (10 µg per dose). Antigens and adjuvants were formulated in phosphate-buffered saline (PBS; pH 7.2; low phosphate formulation; Gibco) prior to immunization.

### DNA vaccines

The *hcp1* gene used in this study had its open reading frame codon optimized for Homo sapiens. Gene optimization and synthesis were performed using a contract service (TWIST). A synthetic human codon optimized (*Homo sapiens*) hcp1 gene (GenBank: QRM26608.10) was inserted between the *Not*I and *Bgl*II sites of the DNA vaccine vector pWRG7077 to create the DNA vaccine pWRG/Hcp1^32^. A second construct (pWRG/Hcp1sec) was identical to pWRG/Hcp1) except an IgGk signal sequence was inserted upstream of the Hcp1 open reading frame. Hcp1 DNA constructs were injected by disposable syringe jet injection via an adjustable-dose PharmaJet® Tropis device at 0.1 mg of DNA in a 0.05 mL volume. The disposable syringe of the PharmaJet® Tropis device was pressed against the shaved skin, and the device delivered a liquid jet into the muscle and overlying tissues^32,34^.

### saRNA vaccine

The self-amplifying plasmid encoding for the Hcp1 gene (GeneBank ID: AAY59317.1) was constructed as previously described^35^. To enable in vitro transcription by T7 RNA polymerase, the plasmid DNA was modified by site-directed mutagenesis of the +1+2 transcription start site nucleotides. Mutagenesis primers were designed using the PrimerX tool and synthesized by IDT (Coralville, IA, USA). The primers were (+1+2 sites are underlined):

5’ – GTAATACGACTCACTATAAGTAGGCGGCGCATGAGAG -3’

5’ – CTCTCATGCGCCGCCTACTTATAGTGAGTCGTATTAC – 3’

Following PCR amplification, parental plasmid DNA was digested with DPN1, and the product was assembled using Gibson Assembly Master Mix (New England Biolabs, Ipswich, MA, USA). The assembly reaction was transformed into Takara Stellar Comp cells (Takara, San Jose, CA, USA) and cultured in LB medium containing 100ppm carbenicillin. Plasmid DNA was purified using the QIAprep Spin Miniprep kit (Qiagen, Germantown, MD, USA) and sequence-verified by Plasmidsaurus (Eugene, OR, USA). In preparation for RNA synthesis, plasmid DNA was linearized with NotI-HF restriction enzyme (New England Biolabs, Ipswich, MA, USA) for 2 hours at 37°C and purified. The self-amplifying construct was synthesized and capped using the HiScribe T7 mRNA Kit with CleanCap Reagent AG (New England Biolabs, Ipswich, MA, USA). Transcripts were subsequently purified using the RNeasy Midi Kit (Qiagen, Germantown, MD, USA) following the manufacturer’s instructions. Purified RNA was stored at -80°C until lipid nanoparticle (LNP) encapsulation.

### mRNA vaccine

The *hcp1* sequence (GenBank: QRM26608.1) was codon optimized (human), synthesized, and cloned into a pT7 vector (VectorBuilder) containing a Kozak consensus sequence, the human Igκ signal sequence, 5′ and 3′ untranslated regions, and a poly(A) tail as described previously^36,37^. The vector was linearized with SapI, and mRNA was generated by *in vitro* transcription, with uridine replaced by N1-mehtylpseudoruidine and co-transcriptional capping performed using the CleanCap Reagent AG (TriLink). The mRNA was then purified and quantified using a Qubit fluorometer. Its size was confirmed by gel electrophoresis under denaturing conditions. The mRNA was stored at −80°C until encapsulation.

The RNA-based constructs (mRNA and saRNA) were encapsulated into LNPs following a standard operating procedure on the NexGen Ignite LNP formulation system (Precision NanoSystems) as described previously^36^, with the following lipid molar percentages: 50% SM-102 (Cayman Chemical), 10% 1,2-distearoyl-sn-glycero-3-phosphocholine (DSPC), 38.5% cholesterol, 1.5% 1,2-dimyristoyl-rac-glycero-3-methoxypolyethylene glycol-2000 (DMG-PEG2000) (Avanti Research). Post-formulation LNPs were dialyzed overnight against phosphate buffered saline (PBS; 0.0067 M PO_4_, 0.154M NaCl, pH 7.0 solution) at 4° C. LNP samples were characterized with the Quant-it™ RiboGreen RNA Assay Kit (Invitrogen) to quantify mRNA content and assess encapsulation efficiency (88.1% and 89.6% for the mRNA and saRNA, respectively). LNP size and monodispersity were assessed using dynamic light scattering with the Zetasizer Nano ZS (Malvern). The final Z-average diameters for the mRNA LNPs and saRNA LNPs were 88.7 nm and 114.4 nm (respectively), with polydispersity index values of 0.08 and 0.19, respectively. LNP samples were formulated with sucrose (10% final concentration), filter-sterilized, aliquoted, and stored at -80 °C

### Outer membrane vesicles

The outer membrane vesicles used in this study were GLP grade material that was manufactured by Catalent Biologics as previously described^38^. The OMV formulation contains 100mM Tris Base, 3% Sucrose, 110mM NaCl, pH 7.4, with a protein concentration of 0.5 mg/ml and final endotoxin measurements of 14 EU/ml. For the current study, OMV was administered at a dose of 0.5 µg and mixed with Hcp-1 immediately prior to administration.

### RhAd52 vaccines

The RhAd52-Hcp1 vaccine was produced as previously described^39^. Briefly the *B. pseudomallei* Hcp1 sequence (GenBank: QRM26608.1) was codon-optimized to humans and synthesized using BioXP3250 (TelesisBio). Replication-incompetent, E1/E3-deleted RhAd52 vectors were produced in HEK293B-55K.TetR cells using a plasmid containing the E1/E3-deleted RhAd52 genome with the E1 region replaced by a transgene cassette encoding the Hcp1 sequence and purified by CsCl density gradient ultracentrifugation. Viral particle concentrations were determined by spectrophotometry. Vectors were sequenced and tested for expression and immunogenicity in mice before use.

### Challenge strain and aerosol procedures

The aerosol challenge strain, *B. pseudomallei* K96243, is a virulent strain from Thailand that is often used in laboratory studies and was grown and prepared as described previously^14,40,41^. In brief, a frozen stock of *B. pseudomallei* K96243 was grown in Glycerol Tryptone broth (GTB; final concentrations of 4% glycerol, 1% tryptone, and 5 μg/mL NaCl) at 37°C with shaking at 200 rpm until late log phase (approximately 16 h). The bacteria were harvested, resuspended in GTB, and quantified by OD_620_ estimation. Small particle aerosols (1–3 μm) were generates using the Biaera system (Biaera, https://www.biaera.com). As previously described, the estimated inhaled doses were calculated by using Guyton’s formula based on the CFU/mL determination of an all-glass impinger collection medium^40–42^. The actual delivered dose of bacteria, as the number of colony forming units (CFU), was verified by plate counts on sheep blood agar plates. For median lethal doses calculations, a value of 468 CFU represented an LD_50_^43^.

### Animals and vaccination conditions

All animal research was conducted under an animal use protocol approved by the USAMRIID and BIDMC Institutional Animal Care and Use Committee (IACUC) in compliance with the Animal Welfare Act, Public Health Service Policy, and other federal statutes and regulations relating to animals and experiments involving animals. The facility where this research was conducted is accredited by the AAALAC International and adheres to the principles stated in The Guide for the Care and Use of Laboratory Animals (National Research Council, 2011).

Female C57BL/6 mice were obtained from Charles River (Frederick, MD) and were 7-10 weeks of age at time of initial vaccination. All CPS-CRM197 vaccines were injected subcutaneously (SC) on Days 0 (prime) and 28 (boost) in a total volume of 100 µl. DNA was administered SC/IM via an adjustable-dose PharmaJet® Tropis as described above. RNA-based vaccines were injected intramuscularly (IM) in a total volume of 100 µl (split 50 µl/leg).

### Clinical observations and sample collections

Challenged mice were observed at least daily for 60 days for clinical signs of illness. Early intervention endpoints were used during all studies and mice were euthanized when moribund, according to an endpoint score sheet. Animals were scored on a scale of 0-9: 0-2 = no significant clinical signs (e.g., slightly ruffled fur); 3-4 = significant clinical symptoms such as subdued behavior, hunched appearance, absence of grooming, hind limb issues of varying severity and/or pyogranulomatous swelling of varying severity (increased monitoring was warranted); > 5 = distress. Those animals receiving a score of > 5 were euthanized with a pentobarbital-based euthanasia solution given intraperitoneally (IP). Animals which survived were euthanized at the study endpoint and necropsied for tissue collection for bacteriological analyses. For sample collections, mice were deeply anesthetized with approximately 0.3 ml/20 g of body weight with a mixture of ketamine (10 mg/ml)-acepromazine (1 mg/ml)-xylazine (2 mg/ml), underwent a terminal blood collection via the axillary vessels, and then were euthanized by cervical dislocation prior to organ harvesting. When mice met pre-determined euthanasia criteria and they were not in the sampling cohorts, mice were euthanized by CO_2_ exposure or by barbiturate overdose through intraperitoneal injection (approximately 0.15 ml for 20 g of body weight) of Euthasol^®^ euthanasia solution (or equivalent) and then death was confirmed by cervical dislocation.

### Bacteriology

The number of viable bacteria present in tissues of mice were determined on Day 3 post challenge and for survivors at the study endpoint. The tissues collected from necropsied mice included lung, spleen, brain, and blood. Lung, brain, and spleen tissues were weighed, rinsed in sterile PBS, suspended in 1 ml of PBS, and homogenized with disposable PRECISION™ homogenizers (Covidien, Dublin, Ireland). The CFU of the homogenates were determined on sheep blood agar plates. Undiluted homogenate and 10-fold dilutions in PBS were plated in duplicate to determine sterility. The values reported were the geometric mean (GM) and geometric standard deviation (GSD) of CFU/ml of blood and CFU/g of organ. The limit of detection (LOD) was approximately 10-100 CFU/ml blood or 5 CFU/organ.

### Enzyme-linked immunosorbent assays (ELISAs)

The total immunoglobulin G (IgG) responses to the vaccine antigens were assessed using blood collected at various timepoints before challenge in immunized mice. The blood was obtained via submandibular collection techniques or collected as terminal blood collections under deep anesthesia via axillary vessels. Submandibular collections were obtained from all mice involved in the study at Day 27, Day 35, and Day 45, and from a subset of mice at Day -1 to confirm low baseline levels prior to vaccination. Terminal blood collections were performed on subsets of 5 mice per group on Day 35, Day 56 (the day of challenge), and Day 59 (3 days post-challenge). IgG titers were determined by ELISA as described previously^40^, using plate coated at 4°C overnight with 2 μg/ml of purified CPS or Hcp1 capture antigen. The titer results were reported as the reciprocal of the highest dilution giving a mean OD of at least 0.100 ± 1 SD at 450 nm with a reference filter (570 nm). The limit of detection was a reciprocal titer of 50 and samples with an antibody titer of ≤ 50 were considered negative. The secondary antibody used for detection was goat anti-mouse IgG horseradish peroxidase conjugate obtained from Southern Biotechnology Associates, Inc. (Birmingham, AL).

### Splenocyte collection and preparation

Seven days post vaccination (Day 35), and on the day of challenge (Day 56), spleens were collected from 5 necropsied C57BL/6 mice in each vaccine group, and the splenocytes were isolated and prepared for *in vitro* analysis. In brief, splenocytes were extracted through manual disruption of spleens in RPMI 1640 (ThermoFisher, Grand Island, NY). The large debris was removed, the splenocyte-containing supernatant was collected and washed in RPMI 1640, and the cell pellet was resuspended in Ammonium-Chloride-Potassium (ACK) Lysis buffer (Lonza, Walkersville, MD). After incubation for 5 min at room temperature, RPMI 1640 was added to stop the reaction. After removal of cell debris and washing of the cells, the final splenocyte pellet was resuspended in CTL-Test Medium (CTL, Shaker Heights, OH) with 1% L-Glutamine. The cells were counted with a TC20 Cell Counter (BioRad) and splenocytes were diluted to a concentration of 8 x 10^6^/ml in CTL-Test medium for use in the ELISpot *in vitro* stimulation assay.

### Enzyme-linked ImmunoSpot assays

Cellular immune responses in the immunized animals were assessed using Enzyme-Linked ImmunoSpot (ELISPOT) assays that measured IFN-γ secretion by splenocytes (predominantly activated T cells) after *in vitro* stimulation with 10 μg/ml Hcp1. Cells from each mouse were evaluated in duplicate, in independent stimulation conditions. A solution of phorbol 12-myristate 13-acetate (PMA; 100 ng/ml) and ionomycin (0.5 µg/ml) was used as the positive control stimulant and resulted in uniformly strong signals, while medium alone was used as a negative control (data not shown). Briefly, 96-well plates were coated overnight at 4°C with capture anti-mouse IFN-γ monoclonal antibody. Plates were washed with PBS and CTL-Test medium (ImmunoSpot, Shaker Heights, OH) containing Hcp1, PMA/ionomycin, or media alone was added to each well. Plates were allowed to equilibrate for 15 min in the incubator, and then splenocytes in CTL-Test were added to the wells at a final concentration of 8 x 10^5^ cells/well. Plates were incubated for 24 h at 37°C. Plates were washed twice each with PBS and 0.05% Tween-PBS to remove cells, then biotinylated anti-mouse IFN-γ monoclonal antibody was added, and after 2 h incubation at room temperature, plates were washed three times with 0.05% Tween-PBS. Streptavidin-alkaline phosphatase conjugate was added, and plates were incubated for 30 min. After two washes each with 0.05% Tween-PBS and distilled water, developer solution was added according to manufacturer’s recommendations. The reaction was stopped after 15 min by washing the plates three times with distilled water and air-drying overnight. Spots were scanned with an automated ELISPOT reader (CTL-Immunospot S6 Analyzer, CTL, Germany) using ImmunoSpot^®^ software. T-cell responses were quantitated as spot-forming cells (SFC) per 10^6^ splenocytes.

### Statistical analyses

Statistical analyses were performed with Python. Bacterial burdens were analyzed separately for each tissue using two-sided Kruskal-Wallis tests followed by tie-corrected Dunn’s multiple-comparison tests comparing each vaccinated group with PBS. *P* values were adjusted by the Holm-Bonferroni method across the vaccine-versus-PBS comparisons within each tissue. Values at the assay detection limit were retained as recorded, and missing observations were excluded. Data are presented as individual animals with median values. For group-level bacterial burden summaries, organ-specific CFU burdens were summarized as group medians for blood, spleen, lung, and brain. Median CFU values were log_10_-transformed, and the mean log_10_ burden across organs was calculated as the arithmetic mean of the available organ-specific log_10_ median values. Missing organ-level values were excluded from the mean. Adjusted *P* < 0.05 was considered statistically significant. \**P* < 0.05, \*\**P* < 0.01, \*\*\**P* < 0.001, \*\*\*\**P* < 0.0001.

---

**Figure S1.**
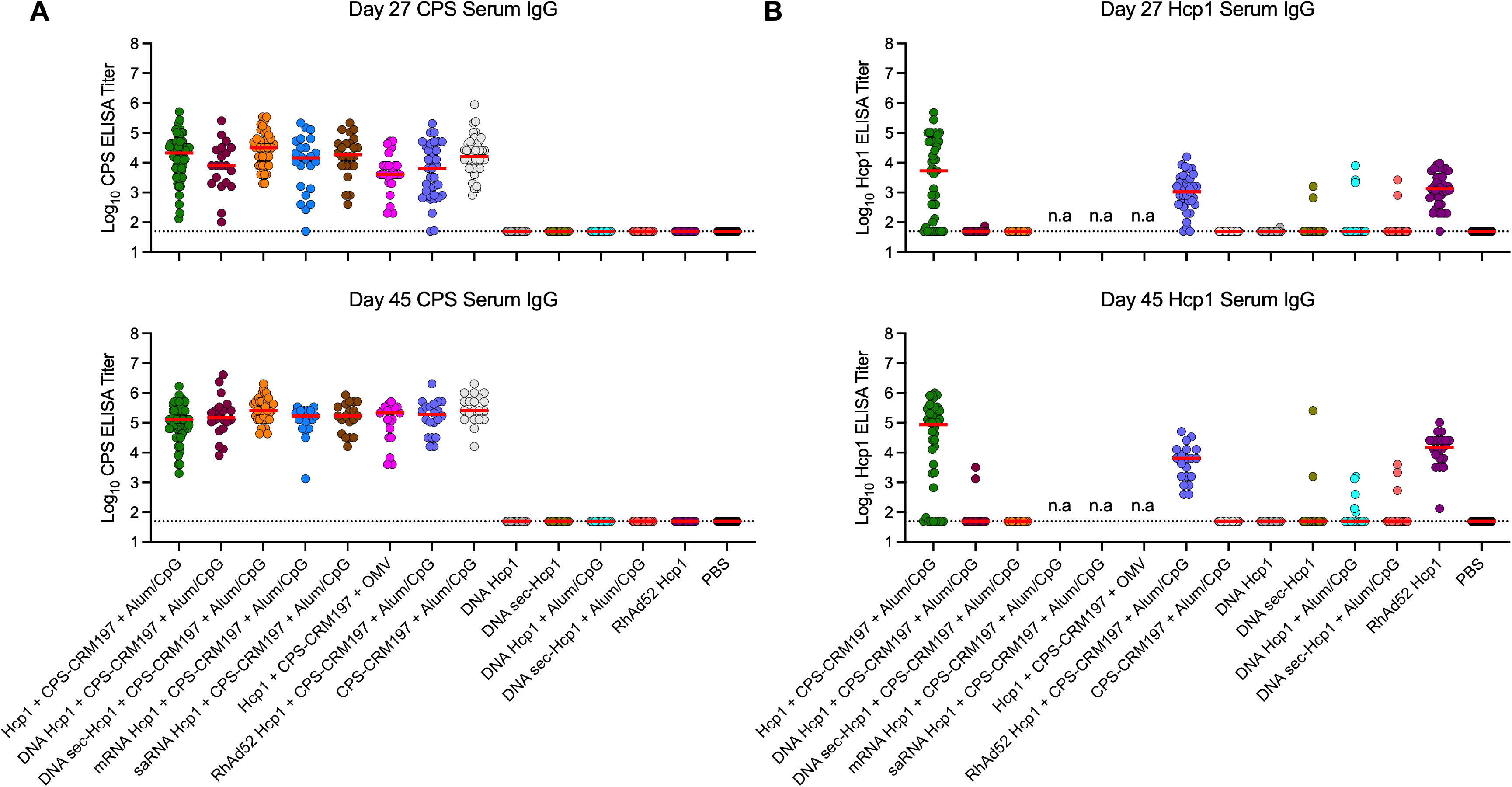
Pre-challenge serum IgG timepoints. Serum ELISA responses at the intermediate pre-challenge timepoints. Panel A shows Day 27 and Day 45 CPS serum IgG, Panel B shows Day 27 and Day 45 Hcp1 serum IgG. Each point represents an individual mouse, and red horizontal lines indicate group medians. Titers are shown as log_10_ ELISA titers. n.a. indicates groups for which measurements were not available at that timepoint. These panels provide additional kinetics context supporting the main pre-challenge humoral-response figures.

**Figure S2.**
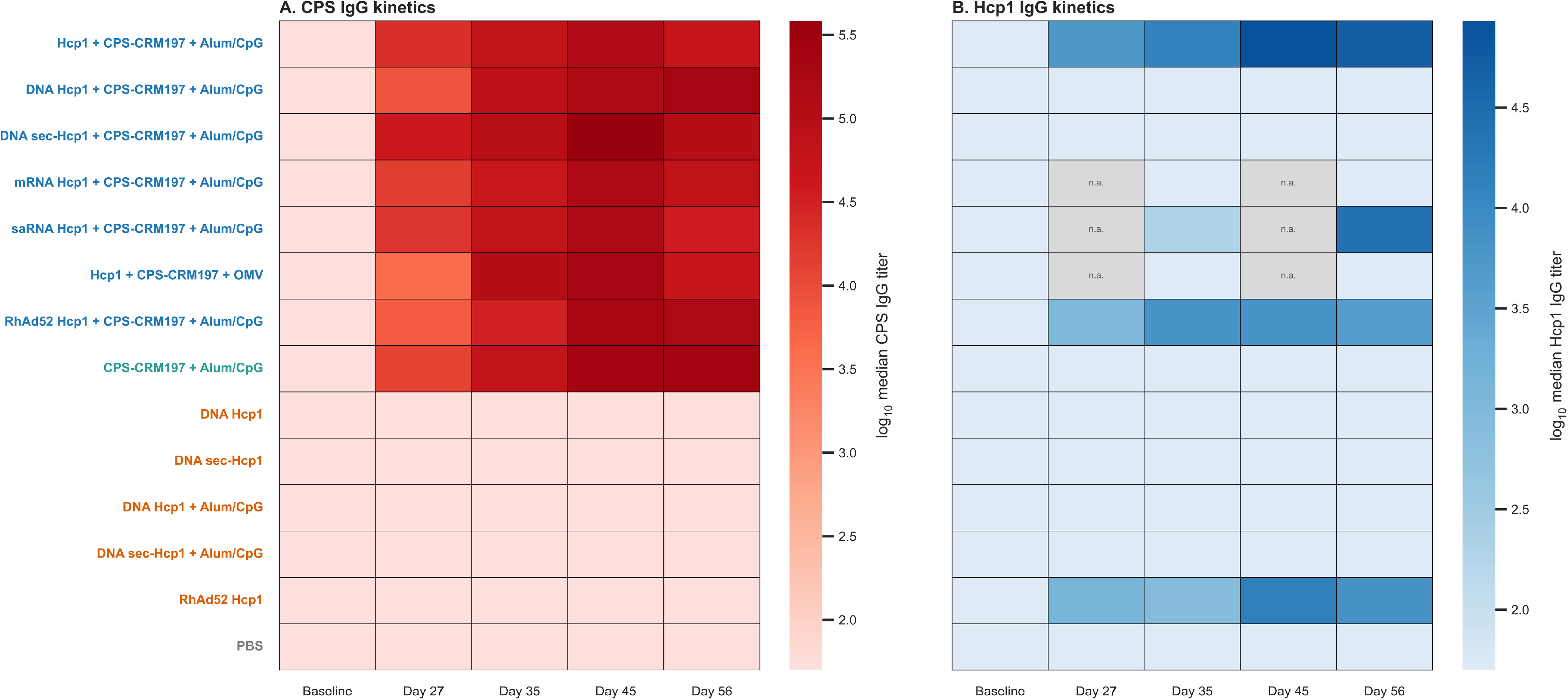
Group-level immunogenicity kinetics across vaccine groups. Group-level kinetics heatmaps showing median serum IgG titers over time for CPS and Hcp1 across vaccine groups. Panel A shows CPS IgG kinetics and Panel B shows Hcp1 IgG kinetics. Columns represent baseline, Day 27, Day 35, Day 45, and Day 56 where available; rows represent vaccine groups. Cell intensity reflects group-level median titer on a log_10_ scale within each antigen panel. Gray cells labeled n.a. indicate unavailable measurements and were not interpolated.

**Figure S3.**
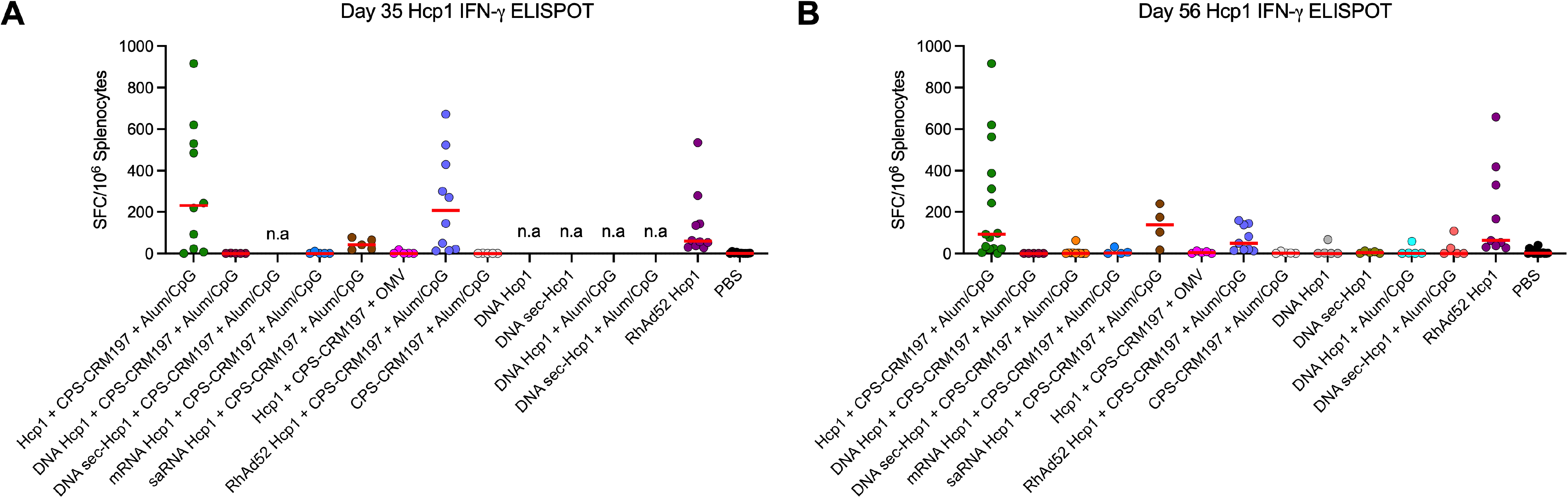
Hcp1 IFN-γ ELISPOT responses at Day 35 and Day 56. Pre-challenge Hcp1-directed T cell responses measured by IFN-γ ELISPOT. Panel A shows Day 35 responses and Panel B shows Day 56 responses. Each point represents an individual mouse, and red horizontal lines indicate group medians. Media subtracted responses are displayed as spot-forming cells (SFC) per 10^6^ splenocytes. n.a. indicates groups without available measurements at the plotted timepoint.

**Figure S4.**
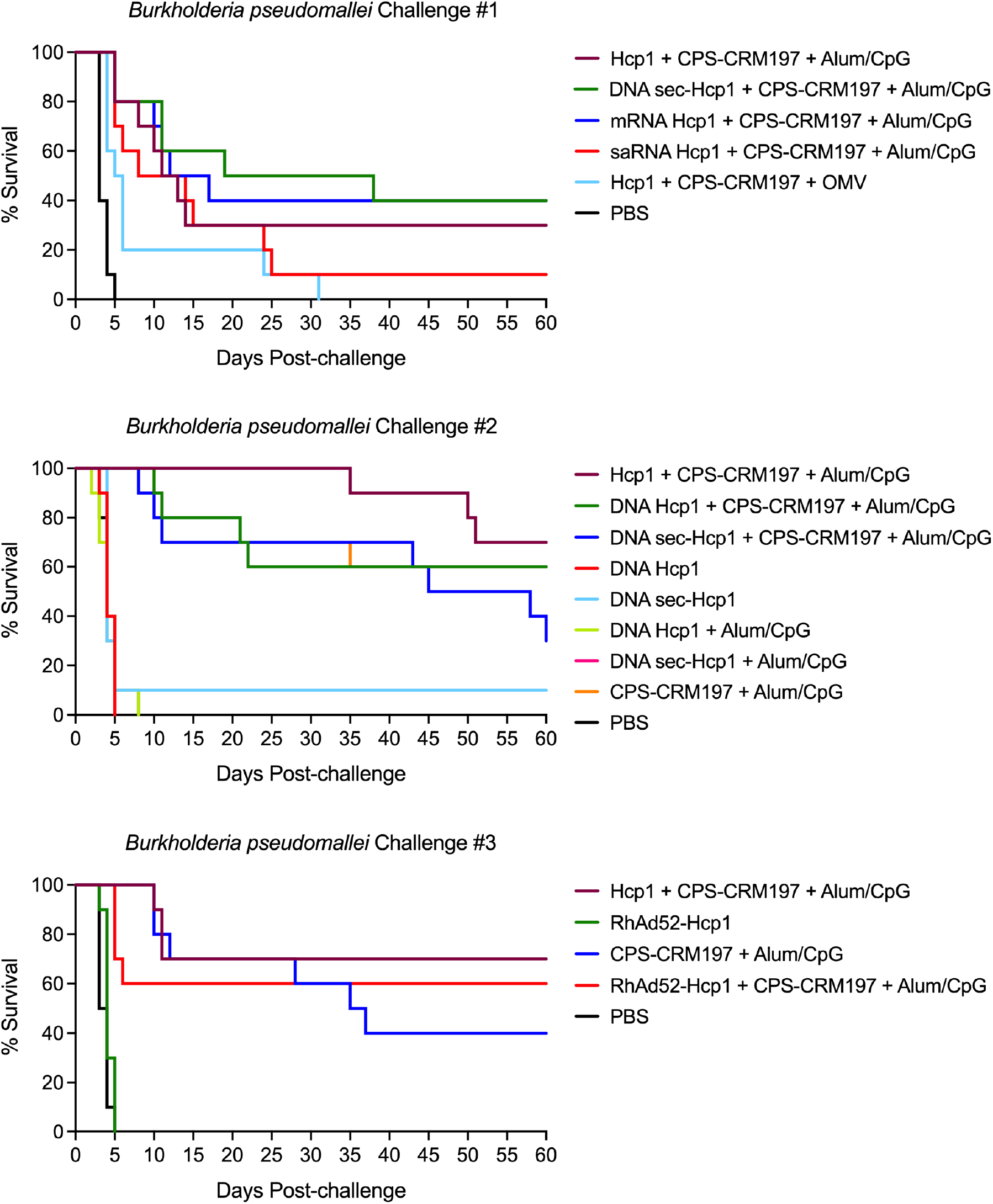
Survival after challenge across multiple challenge studies. Kaplan-Meier survival curves after challenge with *B. pseudomallei* K96243. Top panel shows survival across vaccine groups after challenge #1 with ∼8.2 LD_50_. Middle panel shows survival across vaccine groups after challenge #2 with ∼4.5 LD_50_. Bottom panel shows survival across vaccine groups after challenge #3 with ∼5 LD_50_.

**Figure S5.**
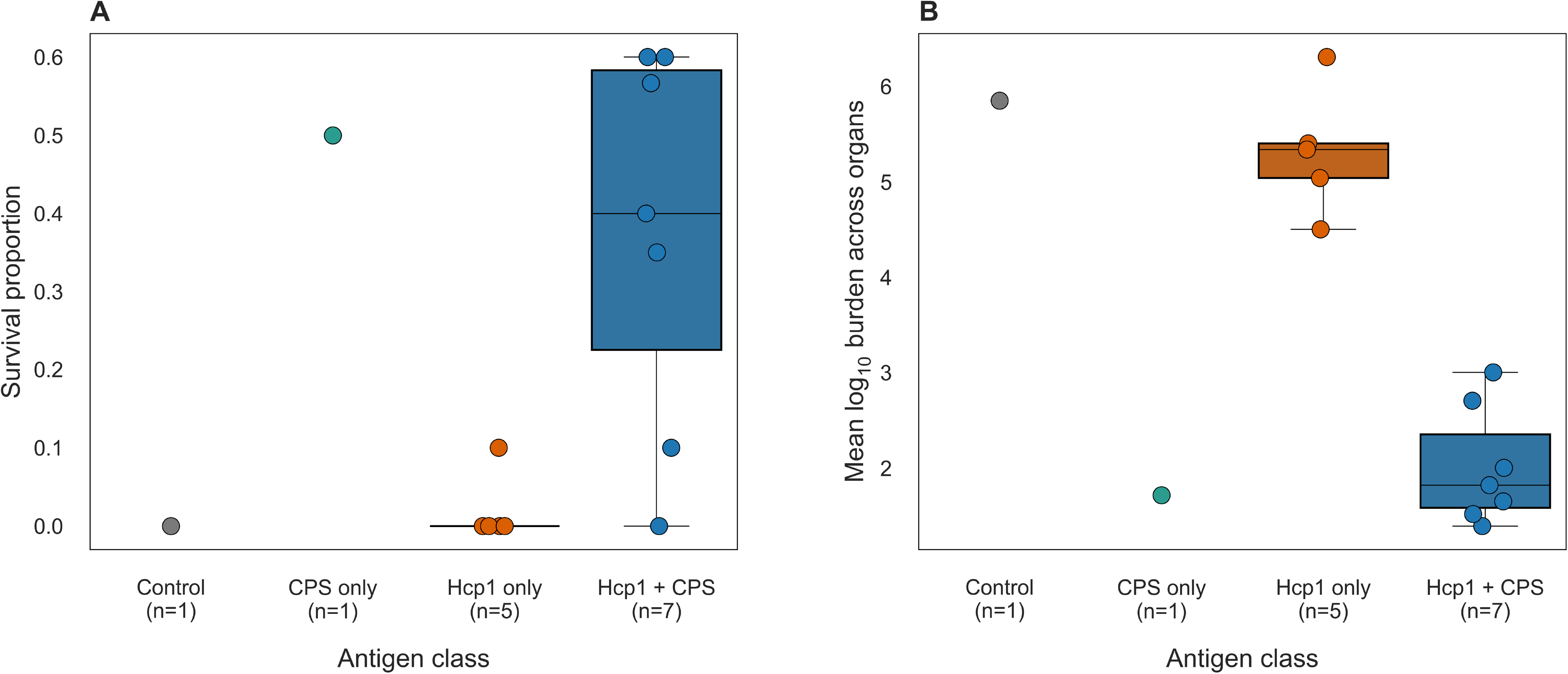
Antigen-class summary of survival and burden outcomes. Group-level comparison of major protection endpoints after collapsing vaccine groups by antigen class. Panel A shows survival proportion by antigen class, and Panel B shows mean log_10_ bacterial burden across organs by antigen class, where mean log_10_ bacterial burden refers to the arithmetic mean of the available organ-specific log_10_ median CFU values. Boxplots summarize vaccine-group-level values within each antigen class, and the points represent individual vaccine groups, with n indicating the number of vaccine groups per antigen class.

**Figure S6.**
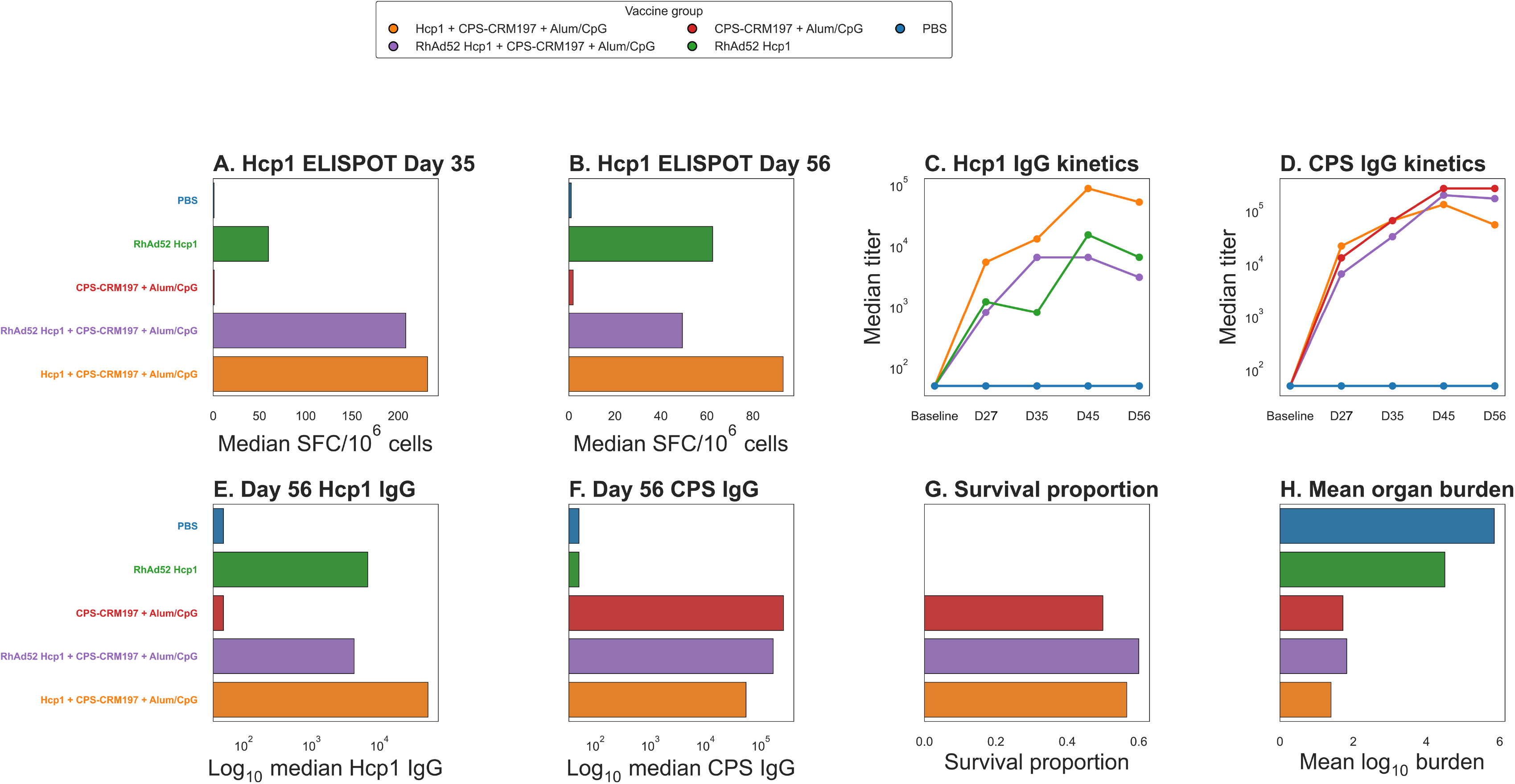
Focused comparison of CPS-CRM197 alone, selected CPS-CRM197 + Hcp1 formulations, RhAd52 Hcp1, and PBS. Focused group-level comparison of CPS-CRM197 + Alum/CpG, Hcp1 + CPS-CRM197 + Alum/CpG, RhAd52 Hcp1 + CPS-CRM197 + Alum/CpG, RhAd52 Hcp1, and PBS. Panel A shows group-median Hcp1 IFN-γ ELISPOT responses at Day 35, and Panel B shows the corresponding group-median Hcp1 IFN-γ ELISPOT responses at Day 56, expressed as spot-forming cells (SFC) per 10^6^ cells. Panel C shows Hcp1 IgG kinetics and Panel D shows CPS IgG kinetics across available pre-challenge timepoints. Panel E shows Day 56 group-median Hcp1 IgG and Panel F shows Day 56 group-median CPS IgG on log_10_-scaled axes. Panel G shows survival proportion, and Panel H shows mean log_10_ bacterial burden across organs, where lower values indicate better protection. All panels are based on group-level summaries only; no panel should be interpreted as a same-animal correlate analysis.

**Figure S7.**
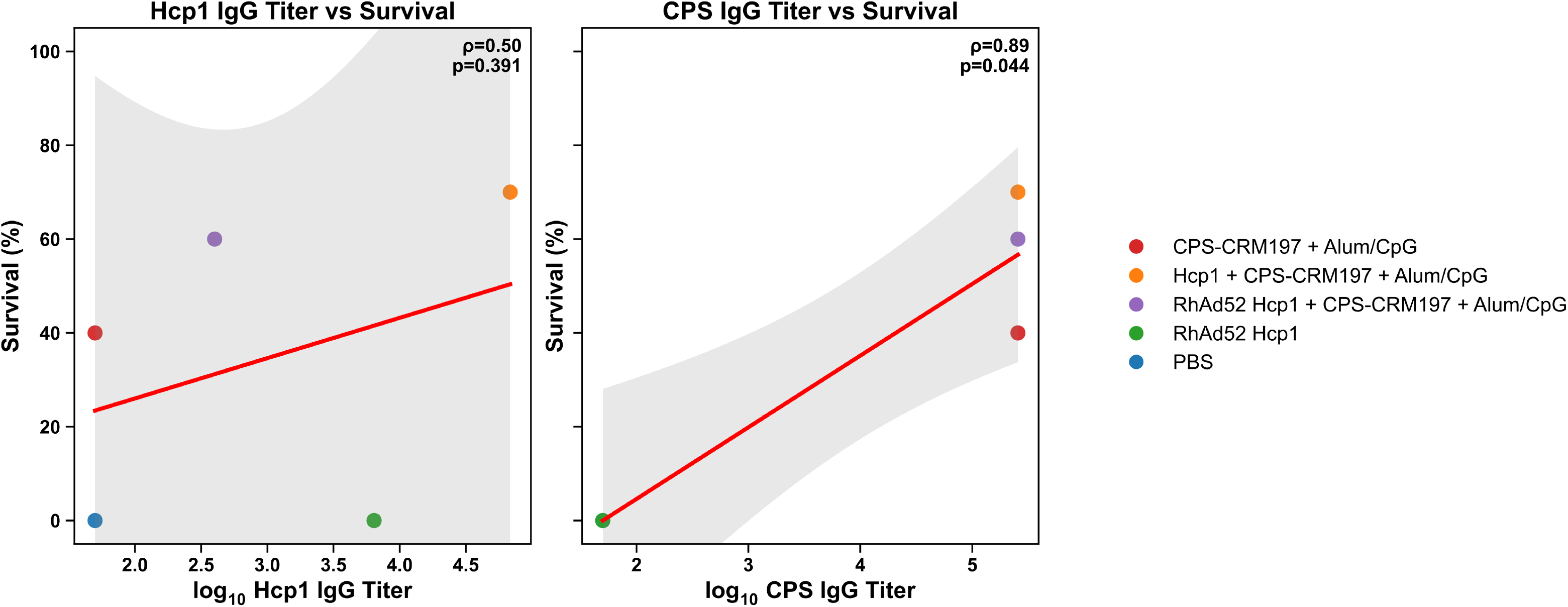
Group-level associations between survival and pre-challenge humoral immunity. Scatterplots showing group-level associations between pre-challenge serum antibody responses and survival in the focused five-group anchor set. The left panel shows log_10_ Hcp1 IgG titer versus survival, and the right panel shows log_10_ CPS IgG titer versus survival. Each point represents one vaccine group. Red lines indicate fitted trend lines with gray confidence shading. Spearman rho and p values are shown in each panel.

**Figure S8.**
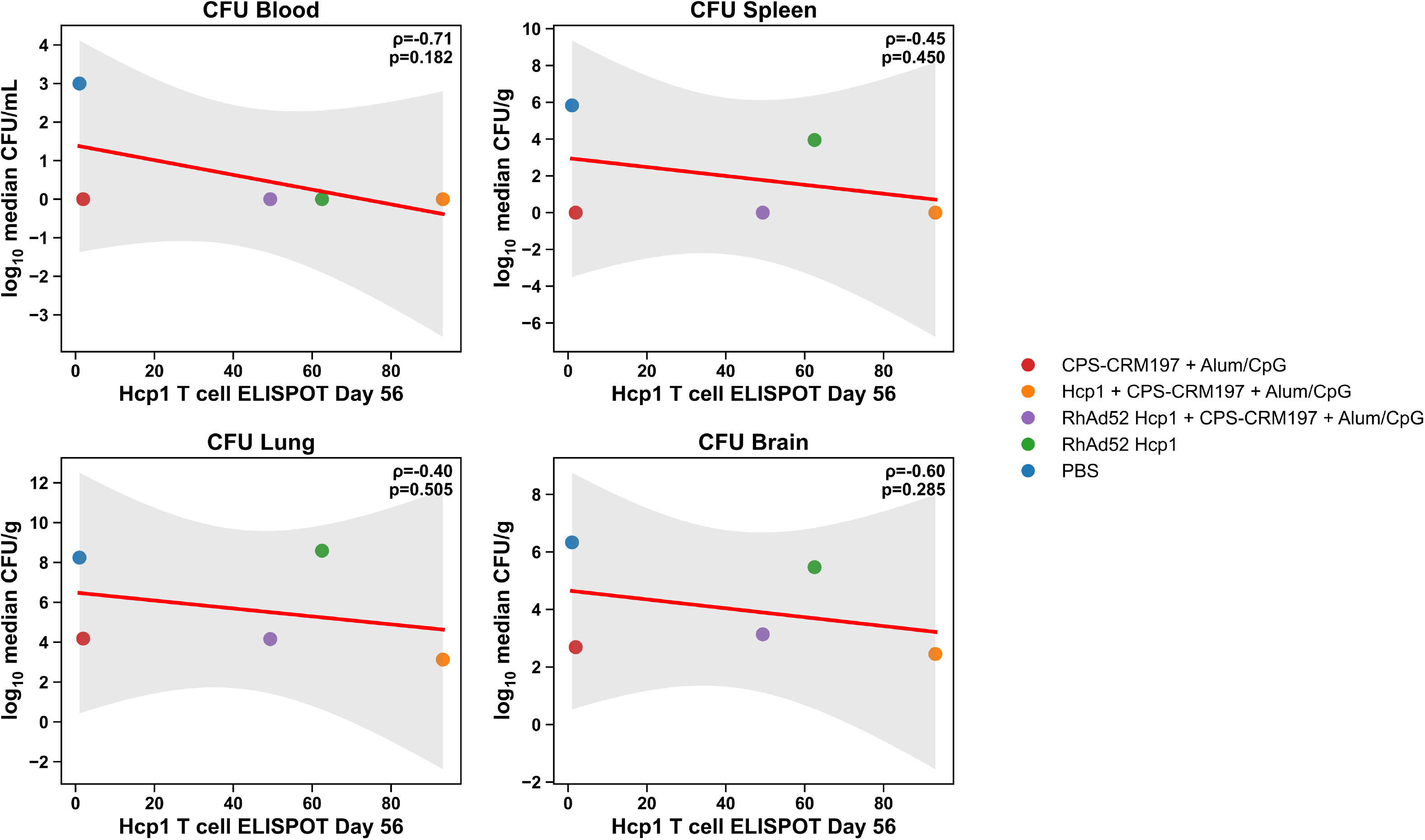
Group-median Hcp1 T cell ELISPOT Day 56 associations with organ burden. Group-median associations between Day 56 Hcp1 T cell ELISPOT responses and organ burden with ELISPOT data. Panels show log_10_ median blood CFU (**A**), log_10_ median spleen CFU (**B**), log_10_ median lung CFU (**C**), and log_10_ median brain CFU (**D**) versus Hcp1 T cell ELISPOT Day 56, expressed as SFC per 10^6^ cells. Each point represents one vaccine group and is colored according to the explicit five-group legend. Red lines indicate fitted trend lines. Spearman rho, p value, and n are shown in each panel.

**Figure S9.**
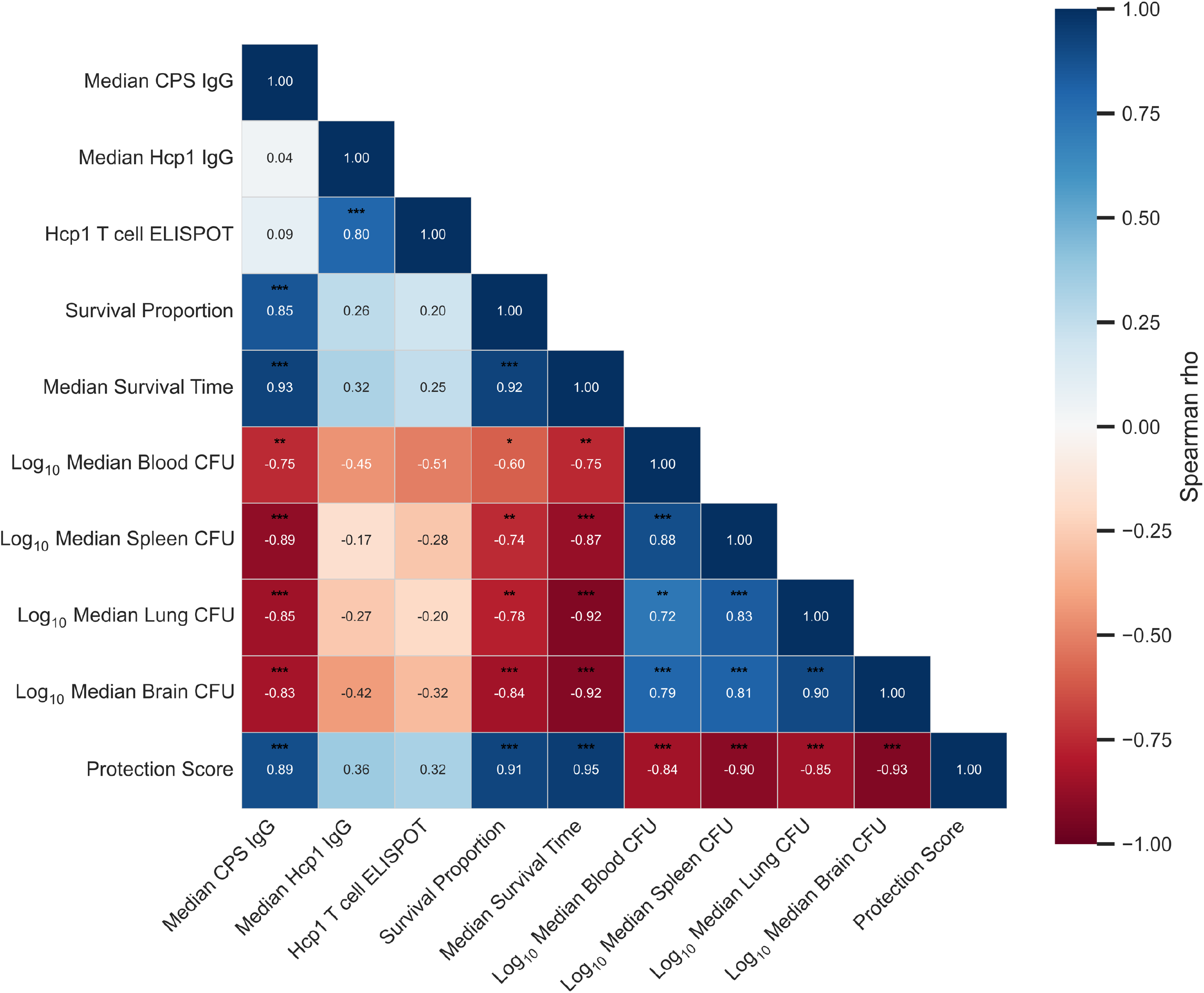
Group-level correlation matrix across key variables. Group-level correlation matrix summarizing Spearman correlations among the key variables: median CPS IgG, median Hcp1 IgG, Hcp1 T cell ELISPOT, survival proportion, median survival time, log_10_ median blood CFU, log_10_ median spleen CFU, log_10_ median lung CFU, log_10_ median brain CFU, and protection score. Cell color indicates correlation direction and magnitude. Numeric values indicate Spearman rho. Significance markers denote nominal association strength: * p < 0.05, ** p < 0.01, *** p < 0.001.

**Figure S10.**
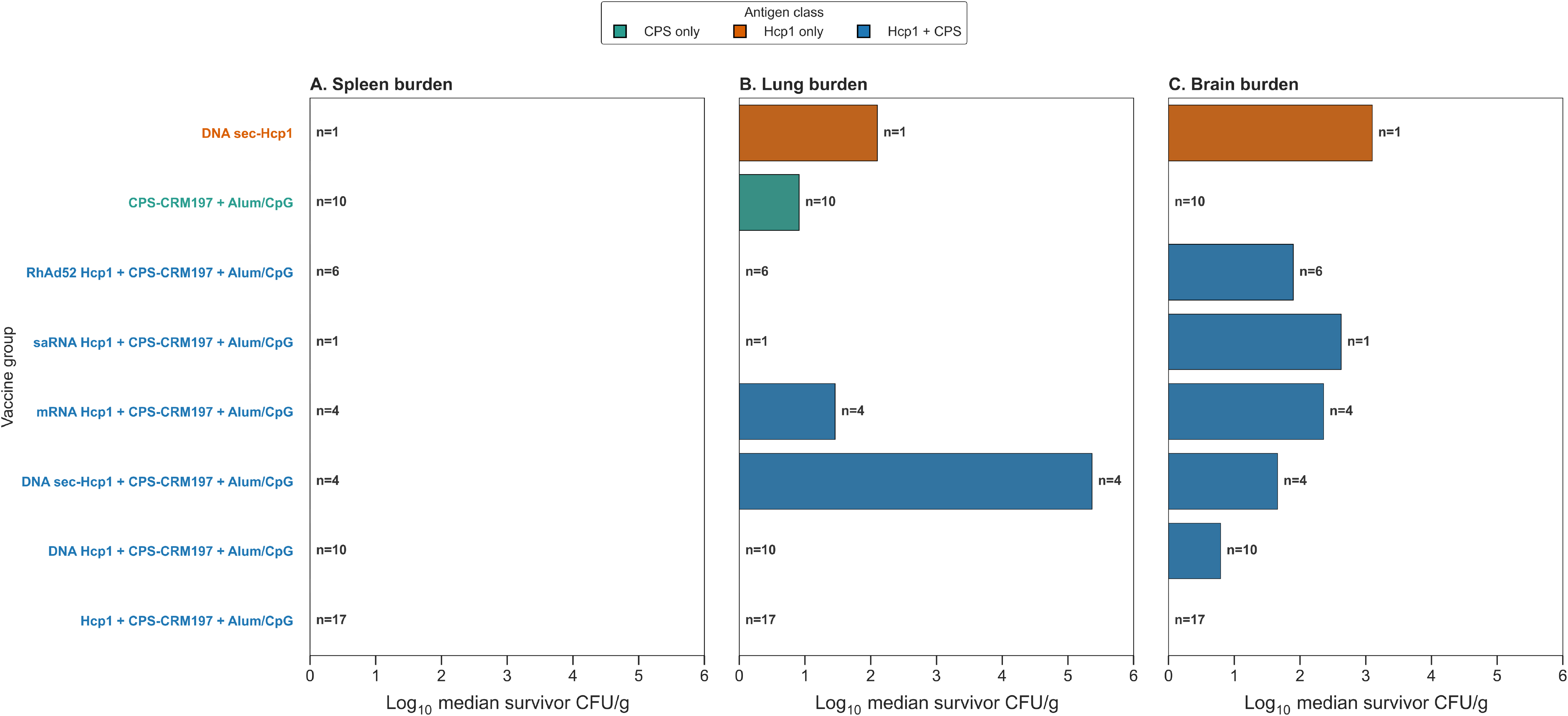
End-of-study survivor bacterial burden. Panel A shows spleen burden, Panel B shows lung burden, and Panel C shows brain burden, each displayed as log10 median survivor CFU/g. Only groups with survivor-derived end-of-study specimens are included. Bars represent group medians, and n values indicate the number of survivor samples contributing to each group-level estimate. Groups are colored by antigen class.

## References

1. Wiersinga WJ, Virk HS, Torres AG, et al. Melioidosis. Nat Rev Dis Primers 2018;4:17107.

2. Meumann EM, Limmathurotsakul D, Dunachie SJ, Wiersinga WJ, Currie BJ. Burkholderia pseudomallei and melioidosis. Nature Reviews Microbiology 2024;22:155–69.

3. CDC. Clinical Overview of Melioidosis. 2025.

4. Limmathurotsakul D, Golding N, Dance DA, et al. Predicted global distribution of Burkholderia pseudomallei and burden of melioidosis. Nat Microbiol 2016;1:15008.

5. Currie BJ, Mayo M, Ward LM, et al. The Darwin Prospective Melioidosis Study: a 30-year prospective, observational investigation. Lancet Infect Dis 2021;21:1737–46.

6. Petras JK, Elrod MG, Ty MC, et al. Locally Acquired Melioidosis Linked to Environment - Mississippi, 2020-2023. N Engl J Med 2023;389:2355–62.

7. Hall CM, Jaramillo S, Jimenez R, et al. Burkholderia pseudomallei, the causative agent of melioidosis, is rare but ecologically established and widely dispersed in the environment in Puerto Rico. PLoS Negl Trop Dis 2019;13:e0007727.

8. Sullivan RP, Marshall CS, Anstey NM, Ward L, Currie BJ. 2020 Review and revision of the 2015 Darwin melioidosis treatment guideline; paradigm drift not shift. PLoS Negl Trop Dis 2020;14:e0008659.

9. Anothaisintawee T, Harncharoenkul K, Poramathikul K, et al. Efficacy of drug treatment for severe melioidosis and eradication treatment of melioidosis: A systematic review and network meta-analysis. PLoS Negl Trop Dis 2023;17:e0011382.

10. Zhu K, Li G, Li J, et al. Hcp1-loaded staphylococcal membrane vesicle vaccine protects against acute melioidosis. Front Immunol 2022;13:1089225.

11. Burtnick MN, Heiss C, Roberts RA, Schweizer HP, Azadi P, Brett PJ. Development of capsular polysaccharide-based glycoconjugates for immunization against melioidosis and glanders. Front Cell Infect Microbiol 2012;2:108.

12. Burtnick MN, Shaffer TL, Ross BN, et al. Development of Subunit Vaccines That Provide High-Level Protection and Sterilizing Immunity against Acute Inhalational Melioidosis. Infect Immun 2018;86.

13. Biryukov SS, Cote CK, Klimko CP, et al. Evaluation of two different vaccine platforms for immunization against melioidosis and glanders. Front Microbiol 2022;13:965518.

14. Biryukov SS, Cote CK, Klimko CP, et al. Comparison of homologous and heterologous vaccination strategies for combating disease caused by Burkholderia pseudomallei. Front Immunol 2025;16:1596265.

15. Tullius Michael V, Bowen Richard A, Back Peter S, Masleša-Galić S, Nava S, Horwitz Marcus A. LVS ΔcapB-vectored multiantigenic melioidosis vaccines protect against lethal respiratory Burkholderia pseudomallei challenge in highly sensitive BALB/c mice. mBio 2024;15:e00186–24.

16. Lafontaine ER, Chen Z, Huertas-Diaz MC, et al. The autotransporter protein BatA is a protective antigen against lethal aerosol infection with Burkholderia mallei and Burkholderia pseudomallei. Vaccine: X 2019;1:100002.

17. Muruato LA, Tapia D, Hatcher CL, et al. Use of Reverse Vaccinology in the Design and Construction of Nanoglycoconjugate Vaccines against Burkholderia pseudomallei. Clin Vaccine Immunol 2017;24.

18. Scott AE, Burtnick MN, Stokes MG, et al. Burkholderia pseudomallei capsular polysaccharide conjugates provide protection against acute melioidosis. Infect Immun 2014;82:3206–13.

19. Klimko CP, Shoe JL, Rill NO, et al. Layered and integrated medical countermeasures against Burkholderia pseudomallei infections in C57BL/6 mice. Front Microbiol 2022;13:965572.

20. Sengyee S, Weiby SB, Rok IT, Burtnick MN, Brett PJ. Melioidosis vaccines: recent advances and future directions. Front Immunol 2025;16:1582113.

21. Heiss C, Burtnick MN, Wang Z, Azadi P, Brett PJ. Structural analysis of capsular polysaccharides expressed by Burkholderia mallei and Burkholderia pseudomallei. Carbohydr Res 2012;349:90–4.

22. Reckseidler-Zenteno SL, DeVinney R, Woods DE. The capsular polysaccharide of Burkholderia pseudomallei contributes to survival in serum by reducing complement factor C3b deposition. Infect Immun 2005;73:1106–15.

23. Warawa JM, Long D, Rosenke R, Gardner D, Gherardini FC. Role for the Burkholderia pseudomallei capsular polysaccharide encoded by the wcb operon in acute disseminated melioidosis. Infect Immun 2009;77:5252–61.

24. Jones SM, Ellis JF, Russell P, Griffin KF, Oyston PCF. Passive protection against Burkholderia pseudomallei infection in mice by monoclonal antibodies against capsular polysaccharide, lipopolysaccharide or proteins. J Med Microbiol 2002;51:1055–62.

25. AuCoin DP, Reed DE, Marlenee NL, et al. Polysaccharide specific monoclonal antibodies provide passive protection against intranasal challenge with Burkholderia pseudomallei. PLoS One 2012;7:e35386.

26. Burtnick MN, Brett PJ, Harding SV, et al. The cluster 1 type VI secretion system is a major virulence determinant in Burkholderia pseudomallei. Infect Immun 2011;79:1512–25.

27. Lim YT, Jobichen C, Wong J, et al. Extended loop region of Hcp1 is critical for the assembly and function of type VI secretion system in Burkholderia pseudomallei. Sci Rep 2015;5:8235.

28. Pumpuang A, Dunachie SJ, Phokrai P, et al. Comparison of O-polysaccharide and hemolysin co-regulated protein as target antigens for serodiagnosis of melioidosis. PLoS Negl Trop Dis 2017;11:e0005499.

29. Pumpuang A, Phunpang R, Ekchariyawat P, et al. Distinct classes and subclasses of antibodies to hemolysin co-regulated protein 1 and O-polysaccharide and correlation with clinical characteristics of melioidosis patients. Sci Rep 2019;9:13972.

30. Sengyee S, Yarasai A, Janon R, et al. Melioidosis Patient Survival Correlates With Strong IFN-gamma Secreting T Cell Responses Against Hcp1 and TssM. Front Immunol 2021;12:698303.

31. Pumpuang A, Paksanont S, Burtnick MN, Brett PJ, Chantratita N. Functional Activities of O-Polysaccharide and Hemolysin Coregulated Protein 1 Specific Antibodies Isolated from Melioidosis Patients. Infect Immun 2022;90:e0021422.

32. Davies ML, Biryukov SS, Klimko CP, et al. Immune responses following DNA vaccination by needle-free injection against Burkholderia pseudomallei hemolysin co-regulated protein 1. Front Immunol 2025;16:1612540.

33. Sengyee S, Orne CE, Weiby SB, et al. Safety and immunogenicity testing of a melioidosis subunit vaccine candidate in cynomolgus macaques. npj Vaccines 2026.

34. Brocato RL, Kwilas SA, Josleyn MD, et al. Small animal jet injection technique results in enhanced immunogenicity of hantavirus DNA vaccines. Vaccine 2021;39:1101–10.

35. He W, Evans AC, Rasley A, et al. Cationic HDL mimetics enhance in vivo delivery of self-replicating mRNA. Nanomedicine 2020;24:102154.

36. Stromberg ZR, Silva EE, Johnston SC, et al. An mRNA vaccine encoding the Ebola virus glycoprotein induces high neutralizing antibody titers and provides strong protection against lethal infections in mouse models. Frontiers in Immunology 2026;16:1682418.

37. Meyer M, Huang E, Yuzhakov O, Ramanathan P, Ciaramella G, Bukreyev A. Modified mRNA-based vaccines elicit robust immune responses and protect guinea pigs from Ebola virus disease. The Journal of infectious diseases 2018;217:451–5.

38. Galeas-Pena M, Hirsch A, Kuang E, et al. A novel outer membrane vesicle adjuvant improves vaccine protection against Bordetella pertussis. NPJ Vaccines 2024;9:190.

39. Abbink P, Lemckert AA, Ewald BA, et al. Comparative seroprevalence and immunogenicity of six rare serotype recombinant adenovirus vaccine vectors from subgroups B and D. Journal of virology 2007;81:4654–63.

40. Trevino SR, Klimko CP, Reed MC, et al. Disease progression in mice exposed to low-doses of aerosolized clinical isolates of Burkholderia pseudomallei. PLoS One 2018;13:e0208277.

41. Bearss JJ, Hunter M, Dankmeyer JL, et al. Characterization of pathogenesis of and immune response to Burkholderia pseudomallei K96243 using both inhalational and intraperitoneal infection models in BALB/c and C57BL/6 mice. PLOS ONE 2017;12:e0172627.

42. Guyton AC. Measurement of the respiratory volumes of laboratory animals. Am J Physiol 1947;150:70–7.

43. Klimko CP, Treviño SR, Moreau AM, et al. The Impact of Age and Sex on Mouse Models of Melioidosis. Pathogens 2020;9.

