## Supplemental Table 1 for "Multi-Platform Vaccine Comparison Establishes CPS-CRM197 as a Benchmark Protective Antigen for Inhalational Melioidosis": Table S1.docx

**Table S1: Statistical comparisons of organ CFUs in vaccinated cohorts compared to PBS group post-challenge.**

| **Organ** | **Comparison_group** | **Control_group** | **Median_log10_difference** | **Z** | **Raw_P** | **Holm_adjusted_P** |
| --- | --- | --- | --- | --- | --- | --- |
| Blood | Hcp1 + CPS-CRM197 + Alum/CpG | PBS | -3.000E+00 | -5.614E+00 | 1.976E-08 | 2.569E-07 |
| Blood | mRNA Hcp1 + CPS-CRM197 + Alum/CpG | PBS | -3.000E+00 | -3.970E+00 | 7.195E-05 | 7.195E-04 |
| Blood | saRNA Hcp1 + CPS-CRM197 + Alum/CpG | PBS | -3.000E+00 | -3.970E+00 | 7.195E-05 | 7.195E-04 |
| Blood | Hcp1 + CPS-CRM197 + OMV | PBS | -3.000E+00 | -2.912E+00 | 3.589E-03 | 2.153E-02 |
| Blood | DNA Hcp1 + CPS-CRM197 + Alum/CpG | PBS | -3.000E+00 | -2.699E+00 | 6.952E-03 | 3.476E-02 |
| Blood | DNA sec-Hcp1 + CPS-CRM197 + Alum/CpG | PBS | -3.000E+00 | -5.021E+00 | 5.130E-07 | 6.156E-06 |
| Blood | DNA Hcp1 | PBS | -1.000E+00 | -1.421E+00 | 1.554E-01 | 6.217E-01 |
| Blood | DNA sec-Hcp1 | PBS | -3.979E-01 | -7.813E-01 | 4.346E-01 | 1.000E+00 |
| Blood | DNA Hcp1 + Alum/CpG | PBS | -6.066E-01 | -9.089E-01 | 3.634E-01 | 1.000E+00 |
| Blood | DNA sec-Hcp1 + Alum/CpG | PBS | 4.216E-01 | 3.473E-01 | 7.284E-01 | 1.000E+00 |
| Blood | CPS-CRM197 + Alum/CpG | PBS | -3.000E+00 | -5.021E+00 | 5.130E-07 | 6.156E-06 |
| Blood | RhAd52 Hcp1 | PBS | -3.000E+00 | -3.299E+00 | 9.706E-04 | 6.794E-03 |
| Blood | RhAd52 Hcp1 + CPS-CRM197 + Alum/CpG | PBS | -3.000E+00 | -3.970E+00 | 7.195E-05 | 7.195E-04 |
| Spleen | Hcp1 + CPS-CRM197 + Alum/CpG | PBS | -5.831E+00 | -5.873E+00 | 4.276E-09 | 5.558E-08 |
| Spleen | mRNA Hcp1 + CPS-CRM197 + Alum/CpG | PBS | -5.831E+00 | -3.389E+00 | 7.004E-04 | 4.903E-03 |
| Spleen | saRNA Hcp1 + CPS-CRM197 + Alum/CpG | PBS | -3.831E+00 | -2.811E+00 | 4.932E-03 | 2.959E-02 |
| Spleen | Hcp1 + CPS-CRM197 + OMV | PBS | -5.831E+00 | -3.696E+00 | 2.188E-04 | 1.750E-03 |
| Spleen | DNA Hcp1 + CPS-CRM197 + Alum/CpG | PBS | -5.831E+00 | -4.274E+00 | 1.918E-05 | 1.918E-04 |
| Spleen | DNA sec-Hcp1 + CPS-CRM197 + Alum/CpG | PBS | -5.831E+00 | -4.811E+00 | 1.503E-06 | 1.653E-05 |
| Spleen | DNA Hcp1 | PBS | -2.001E+00 | -8.920E-01 | 3.724E-01 | 1.000E+00 |
| Spleen | DNA sec-Hcp1 | PBS | -1.588E+00 | -1.663E+00 | 9.639E-02 | 4.820E-01 |
| Spleen | DNA Hcp1 + Alum/CpG | PBS | -2.909E-01 | -1.142E-01 | 9.091E-01 | 1.000E+00 |
| Spleen | DNA sec-Hcp1 + Alum/CpG | PBS | 7.530E-01 | 9.276E-02 | 9.261E-01 | 1.000E+00 |
| Spleen | CPS-CRM197 + Alum/CpG | PBS | -5.831E+00 | -5.167E+00 | 2.374E-07 | 2.849E-06 |
| Spleen | RhAd52 Hcp1 | PBS | -1.881E+00 | -9.562E-01 | 3.390E-01 | 1.000E+00 |
| Spleen | RhAd52 Hcp1 + CPS-CRM197 + Alum/CpG | PBS | -5.831E+00 | -3.868E+00 | 1.099E-04 | 9.895E-04 |
| Lung | Hcp1 + CPS-CRM197 + Alum/CpG | PBS | -5.114E+00 | -5.176E+00 | 2.271E-07 | 2.953E-06 |
| Lung | mRNA Hcp1 + CPS-CRM197 + Alum/CpG | PBS | -3.845E+00 | -3.030E+00 | 2.447E-03 | 2.202E-02 |
| Lung | saRNA Hcp1 + CPS-CRM197 + Alum/CpG | PBS | -2.580E+00 | -1.794E+00 | 7.288E-02 | 5.102E-01 |
| Lung | Hcp1 + CPS-CRM197 + OMV | PBS | -1.635E+00 | -1.077E+00 | 2.814E-01 | 1.000E+00 |
| Lung | DNA Hcp1 + CPS-CRM197 + Alum/CpG | PBS | -4.742E+00 | -3.416E+00 | 6.350E-04 | 6.985E-03 |
| Lung | DNA sec-Hcp1 + CPS-CRM197 + Alum/CpG | PBS | -4.752E+00 | -4.117E+00 | 3.841E-05 | 4.609E-04 |
| Lung | DNA Hcp1 | PBS | 1.505E-01 | -1.358E-01 | 8.920E-01 | 1.000E+00 |
| Lung | DNA sec-Hcp1 | PBS | 4.996E-01 | 4.683E-01 | 6.396E-01 | 1.000E+00 |
| Lung | DNA Hcp1 + Alum/CpG | PBS | -1.354E-01 | -1.499E-01 | 8.809E-01 | 1.000E+00 |
| Lung | DNA sec-Hcp1 + Alum/CpG | PBS | 3.631E-01 | 5.666E-01 | 5.710E-01 | 1.000E+00 |
| Lung | CPS-CRM197 + Alum/CpG | PBS | -4.062E+00 | -3.030E+00 | 2.447E-03 | 2.202E-02 |
| Lung | RhAd52 Hcp1 | PBS | 3.455E-01 | 4.683E-01 | 6.396E-01 | 1.000E+00 |
| Lung | RhAd52 Hcp1 + CPS-CRM197 + Alum/CpG | PBS | -4.085E+00 | -3.325E+00 | 8.845E-04 | 8.845E-03 |
| Brain | Hcp1 + CPS-CRM197 + Alum/CpG | PBS | -3.880E+00 | -5.914E+00 | 3.335E-09 | 4.335E-08 |
| Brain | mRNA Hcp1 + CPS-CRM197 + Alum/CpG | PBS | -2.713E+00 | -2.524E+00 | 1.160E-02 | 8.118E-02 |
| Brain | saRNA Hcp1 + CPS-CRM197 + Alum/CpG | PBS | -3.172E+00 | -2.573E+00 | 1.007E-02 | 8.058E-02 |
| Brain | Hcp1 + CPS-CRM197 + OMV | PBS | -9.306E-01 | -1.829E+00 | 6.744E-02 | 4.046E-01 |
| Brain | DNA Hcp1 + CPS-CRM197 + Alum/CpG | PBS | -3.748E+00 | -3.739E+00 | 1.844E-04 | 2.029E-03 |
| Brain | DNA sec-Hcp1 + CPS-CRM197 + Alum/CpG | PBS | -3.161E+00 | -4.086E+00 | 4.392E-05 | 5.270E-04 |
| Brain | DNA Hcp1 | PBS | -3.838E-01 | -1.492E+00 | 1.358E-01 | 6.791E-01 |
| Brain | DNA sec-Hcp1 | PBS | -2.993E-01 | -1.014E+00 | 3.106E-01 | 1.000E+00 |
| Brain | DNA Hcp1 + Alum/CpG | PBS | -1.031E+00 | -1.098E+00 | 2.721E-01 | 1.000E+00 |
| Brain | DNA sec-Hcp1 + Alum/CpG | PBS | 2.877E-01 | -1.147E-01 | 9.087E-01 | 1.000E+00 |
| Brain | CPS-CRM197 + Alum/CpG | PBS | -3.642E+00 | -3.100E+00 | 1.934E-03 | 1.741E-02 |
| Brain | RhAd52 Hcp1 | PBS | -8.621E-01 | -8.804E-01 | 3.786E-01 | 1.000E+00 |
| Brain | RhAd52 Hcp1 + CPS-CRM197 + Alum/CpG | PBS | -3.197E+00 | -3.248E+00 | 1.163E-03 | 1.163E-02 |
